# MASS-BASED INJECTION STRATEGY FOR INCREASING NATIVE PAGE COMPLEXOME PROFILING DEPTH

**DOI:** 10.64898/2026.11.30.770312

**Authors:** Joanne Du, Katherine A. Overmyer, Benton J. Anderson, Van C. Ledermann, Michael P. Sadowski, Jonathan A. Stefely, Joshua J. Coon

## Abstract

Blue native PAGE (BN-PAGE) followed by LC-MS/MS quantitative proteomics (BN-PAGE-MS) is a key technique for global complexome profiling. BN-PAGE is valuable for its ability to separate protein complexes while preserving native interactions. For BN-PAGE-MS, post-PAGE gel lanes are each sliced width-wise into fractions that are processed for shotgun nLC-MS/MS analysis. Complexome profiling is typically performed with samples injected onto the nLC-MS/MS at constant volume, so that measured protein abundances across fractions reflect in-gel abundances and, thus, the biological distribution of complex sizes and abundances. This volume-based injection approach, however, loads fractions above or below the instrument’s optimal injection mass, which could sacrifice proteomic depth and thus complexome coverage. We introduce a mass-based injection strategy that uses synthetic peptides, spiked into each fraction at constant concentration in constant volume, to computationally normalize protein abundance. Analyzing the bovine heart mitochondrial (BHM) complexome, the benchmark sample for BN-PAGE, we compare the existing volume-based approach against our mass-based approach, finding that the mass-based approach allows for consistent injection at or near the optimal mass – demonstrating increased protein identifications and complexome coverage, particularly of low-abundance complexes.

## Introduction

Operating as components of complexes, proteins perform many critical functions, from DNA replication to energy metabolism.^1–3^ While established techniques such as affinity purification or cryo-EM excel at characterizing components of a single or subset of protein complexes, complexome profiling aims to characterize all the complexes in a sample.^4^ Blue native PAGE-mass spectrometry (BN-PAGE-MS) is one such complexome profiling technique, leveraging the high resolution of PAGE to separate complexes globally and capillary liquid chromatography coupled with tandem mass spectrometry (nLC-MS/MS) to deeply characterize the separated bands.^4–6^ Here, gel lanes are fractionated by slicing width-wise (i.e., 60 1-mm bands per lane). The protein complexes they contain are proteolytically digested and subsequently analyzed by nLC-MS/MS. Proteins that co-migrate, thus identified in the same band, are inferred to complex together. Complexome profiling has been applied extensively to analyze mitochondrial complexes, particularly the oxidative phosphorylation (OXPHOS) complexes critical to aerobic respiration.^4,5,7,8^ BN-PAGE-MS has been key to describing component identity and stoichiometry of these mitochondrial complexes in the yeast *Saccharomyces cerevisiae*,^5^ infectious amoeba,^9^ and humans,^10^ among other organisms.

Due to endogenous variations in protein complex size and abundances, PAGE-separated fractions of a BN-PAGE-MS sample can vary in protein mass by orders of magnitude. The result is that sliced fractions each contain widely varying amounts of protein, posing a dilemma for nLC-MS/MS analysis. The most straightforward approach is to load a constant volume of the tryptic peptides following the in-gel digest. However, this risks overloading peptides in some fractions and underloading peptides in other fractions.^11–13^ When samples are under-loaded onto the instrument, the reduced mass limits both the quantitative figures of merit and the depth of analysis.^12,14^ When over-loaded, sample saturation on the capillary LC column and at the electrospray source reduces chromatographic peak resolution and thus downstream identifications and quantifications.^12,14–16^

These limitations most heavily reduce coverage of low-abundance complexes. BN-PAGE-MS fractions are conventionally injected at constant volume at the cost of proteomic depth, so that fraction-to-fraction variations in sample mass reflect biological distributions of protein complex size as separated by PAGE. We introduce a mass-based injection strategy that can consistently inject optimal mass while preserving fraction-to-fraction variations in mass. By spiking synthetic peptides^17^ into each fraction, we are able to load peptides at consistent mass onto nLC-MS/MS and still normalize protein quantities across fractions back to starting proportions. We demonstrate this approach using bovine heart mitochondria (BHM), a standard and extensively studied sample in BN-PAGE.^18,19^ We show that, at matched load, mass-based injection reproduces volume-based post-normalization abundance profiles, translating to similar protein group identifications and OXPHOS coverage. This allows us to exploit its freedom from the volume-based mean to load near the optimum, increasing proteomic depth and recovery of low-abundance complexes.

## Materials and Methods

### Materials

Bovine heart mitochondria were purchased from Abcam (Cambridge, UK; Cat#AB110338). The following were purchased from Thermo Fisher Scientific (Waltham, MA, USA): n-dodecyl-β-D-maltoside (DDM; Cat#BN2005), NativePAGE™ Sample Buffer and NativePAGE™ 5% G-250 Sample Additive (Cat#BN2008), NativePAGE™ Novex® 3–12% Bis-Tris gels (Cat#BN1001BOX), NativePAGE™ Unstained Protein Standard (Cat#LC0725), NativePAGE™ Cathode Buffer Additive (Cat#BN2002), Pierce™ Quantitative Colorimetric Peptide Assay (Cat#PI23275), methanol (Cat#A456-4), acetonitrile (ACN; Cat#A9554), formic acid (FA; Cat#28905), and tris(hydroxymethyl)aminomethane (Tris; Acros Organics, Cat#327360010). Peptide concentrations were measured on a NanoDrop spectrophotometer (Thermo Fisher Scientific) or, following colorimetric peptide assay, on an Infinite® M200 PRO multi-mode microplate reader from Tecan (Männedorf, Switzerland; Cat# LGE140213-20BL). The following were purchased from Sigma-Aldrich (St. Louis, MO, USA): MgCl_2_ (Cat#M8266-100G), acetic acid (Cat#695092), ammonium acetate (Cat#372331), ammonium bicarbonate (AB; Cat#5.33005.0050), dithiothreitol (DTT; Cat#D9779), chloroacetamide (Cat#C0267), trifluoroacetic acid (TFA; Cat#302031) and urea (Cat#U5378). Bis-Tris (Cat#77877-253) and tris(2-carboxyethyl)phosphine hydrochloride (TCEP; Cat#K831-10G) were purchased from VWR (Radnor, PA, USA), Tricine from Santa Cruz Biotechnology (Dallas, TX, USA; Cat#sc-216103A), MaxNuclease from KactusBio (Waltham, MA, USA; Cat#GMP-NUC-SE101), sequencing-grade trypsin from Promega (Madison, WI, USA; Cat#V5113), lysyl endopeptidase (Lys-C) from FUJIFILM Wako Pure Chemical (Osaka, Japan; Cat#129-02541), BEH C18 particles (1.7 µm, 130 Å) from Waters (Milford, MA, USA), Strata-X solid-phase extraction cartridges (10 mg) from Phenomenex (Torrance, CA, USA; Cat# 8B-S100-AAK) and iRT synthetic peptides (iRT Kit) from Biognosys (Schlieren, Switzerland; Cat#1816351). Stainless steel razor blades were purchased from McMaster-Carr (Elmhurst, IL, USA; Cat#3962A8), 96-well sample-processing plates from Corning (Corning, NY, USA; Cat#3370) and 96-well collection plates from Eppendorf (Hamburg, Germany; Cat#951032107). Water was purified in-house with a Milli-Q system (Merck Millipore, Burlington, MA, USA) and is referred to as Milli-Q water throughout.

### BN-PAGE separation of mitochondrial complexes

Isolated bovine heart mitochondria (BHM) were solubilized as previously described.^9^ Briefly, aliquots of BHM (50 µg) were resuspended in 20 µL of solubilization buffer containing 1% n-dodecyl-β-d-maltoside (DDM), 50 µM MgCl_2_, 20 U MaxNuclease, and 1X NativePAGE™ Sample Buffer. Samples were incubated on ice for 20 minutes, then centrifuged (17,000 × g, 10 minutes, 4 °C). NativePAGE™ 5% G-250 Sample Additive (0.5 µL) was added to the supernatant.

PAGE was performed in NativePAGE™ Novex® 3-12% Bis-Tris Gels using the electrophoretic system XCell SureLock Mini-Cell (Thermo Fisher). Samples (25 µg solubilized BHM) were loaded in alternating wells in 1X NativePAGE™ Sample Buffer. Five lanes of sample were loaded for PAGE separation: three technical replicates (A, B, and C) for comparisons between volume-based and mass-based injections in one gel at mean 120 ng loading, one lane for higher loading mass-based injections at 200 ng, and one lane for quantitative colorimetric calculations of sample mass per fraction. NativePAGE™ Unstained Protein Standard (13 µL) was mixed with NativePAGE™ 5% G-250 Sample Additive (0.33 µL) and loaded on a peripheral lane. PAGE buffers were prepared as follows:^20^ dark cathode buffer (42.6 mM Bis-Tris-HCl; 50 mM Tricine; 1X NativePAGE™ Cathode Buffer Additive; pH 6.8) filled the inner chamber, and anode buffer (42.6 mM Bis-Tris-HCl, 50 mM Tricine, pH 6.8) filled the outer. Electrophoresis was performed on ice at 150 V until the Coomassie dye front reached one-third of the way down the gel. Dark cathode buffer was replaced with light cathode buffer (42.6 mM Bis-Tris-HCl, 50 mM Tricine, 0.1X NativePAGE™ Cathode Buffer Additive, pH 6.8) and electrophoresis continued until the dye front drained from the gel.

### Gel de-staining and fractionation

Gels were incubated at room temperature (RT) for 30 minutes with gentle rocking (20 rpm, open-air rocking shaker, Thermo Fisher) in fixation solution (150 mL; 40% (v/v) methanol; 10% (v/v) acetic acid; 10 mM ammonium acetate). Gels were then incubated at RT for 20 minutes with gentle rocking in de-staining solution (40% (v/v) methanol, 10% (v/v) acetic acid). De-staining solution was drained and replaced for a further 20 minutes of incubation with gentle rocking.

Prior to fractionation, gels were rehydrated by soaking in Milli-Q H_2_O for 2 minutes at RT. Gels were then mounted on a custom-made slicing device, the schematics for which were adapted from those provided by Dr. Matthias Gstaiger:^21^ a 3D-printed box holding 100 stainless steel razor blades pinned 1-mm apart, blade-up, by a screw. Sample lanes were sliced apart but kept in position on the bed of blades, regularly wetted with Milli-Q H_2_O to keep hydrated. Each lane was pressed into the blades and cut into approximately 64 1-mm-thick slices. Each slice was extracted from the blades and sliced into four pieces to increase surface area for de-staining and digestion. Gel pieces were stored in 15 µL of 50% ACN in randomly assigned wells of a 96-well plate for sample processing. Plates were stored at - 80 °C.

### Sample processing for LC-MS/MS

Plates of gel pieces frozen in 50% ACN were thawed at RT, then incubated with agitation to de-stain (500 rpm, 15 minutes, RT; Benchmark Scientific). ACN solution was replaced with 50 mM ammonium bicarbonate (AB; 100 µL) for washing by incubation under the same conditions. Two subsequent washes were performed by replacing AB solution with new AB solution for incubation under the same conditions. Following the removal of AB solution from the final wash, gel pieces were incubated with agitation (500 rpm, 45 minutes, RT) in 10 mM DTT (50 µL) for protein reduction. For protein alkylation, 55 mM chloroacetamide (50 µL) was added to gel pieces for incubation in the dark (1 hour, RT). As before, gel pieces were washed in 50% ACN (100 µL) followed by three washes in 50 mM AB (100 µL), all incubated with agitation (500 rpm, 15 minutes, RT).

Gel pieces were incubated in 100% ACN (100 µL) with agitation (500 rpm, 10 minutes, RT), after which ACN was drawn off and residual ACN was evaporated in a SpeedVac (Thermo Fisher). Gel pieces were then digested in 50 mM AB (50 µL) with 50 ng trypsin per well, incubated with agitation (500 rpm, overnight, RT).

Solution containing digested peptides was transferred to a 96-well collection plate suitable for injection on the LC-MS. Subsequent washes of the gel pieces – HPLC-grade water (50 µL; 20 minutes), then 40% ACN, 0.1% TFA (50 µL; 10 minutes), then 80% ACN, 0.1% TFA in water (50 µL; 10 minutes), each incubated with agitation (500 rpm, RT) – were all collected into the same collection plate. Pooled peptides in the collection plate were dried by SpeedVac.

For quantitative colorimetric calculations of sample mass per fraction, peptides were resuspended in 0.2% formic acid (FA; 10 µL) and iRT synthetic peptides at 1:100 volume to match the solvent background of NanoDrop-quantified and LC-MS/MS-run samples. Peptide concentrations were assayed using the Pierce Quantitative Colorimetric Peptide Assay as per manufacturer protocols and were found to differ from NanoDrop quantifications. Across the four samples analyzed in this study by LC-MS/MS, the mean total peptide mass quantified was 39 ± 4 µg despite 25 µg input, while colorimetric analysis of a single lane quantified 22 µg total, closer to sample input with some expected loss from washing and digestion. However, while colorimetric analysis is likely more accurate, sample mass per BN-PAGE-MS fractions is insufficient to both quantify by colorimetric analysis and analyze by LC-MS/MS.

### Sample preparation for unfractionated proteomics

BHM (50 µg) was resuspended in 50 µL lysis buffer (8 M urea, 100 mM Tris, 10 mM TCEP, 40 mM chloroacetamide) and vortexed, then bath sonicated. Methanol (450 µL) for protein precipitation was added to the sample, which was centrifuged (9,000 × g, 5 minutes, RT). Supernatant was drawn off and the pellet air-dried to remove residual methanol. The pellet was resuspended in lysis buffer (100 µL) and Lys-C (1 µg). Following incubation with agitation (500 rpm, 4 hours, RT), the sample was diluted in Tris Buffer (400 µL; 100 mM, pH 8) and trypsin was added (1 µg). After incubation with agitation (500 rpm, overnight, RT), digestion was quenched with 10% TFA (50 µL). The sample was centrifuged (9,000 × g, 5 minutes, RT) and the supernatant loaded on a Strata-X desalting cartridge (10 mg cartridge) primed with 100% ACN and then 0.2% FA. The sample was washed with 0.2% FA and then eluted in 80% ACN and 0.2% TFA (300 µL), then dried by SpeedVac.

### Data collection by LC-MS/MS

BN-PAGE-MS peptides were resuspended in 10 µL of 0.2% FA containing iRT synthetic peptides at a 1:100 (v/v) ratio. Peptide concentrations were quantified by NanoDrop at 280 nm. NanoDrop was used rather than more accurate quantitative colorimetric assays because, with a maximum of 25 µg BHM loaded per gel lane for high PAGE resolution, BN-PAGE-MS fractions lacked sufficient peptide to be quantified colorimetrically within the assay’s linear range while retaining sample for LC-MS/MS. Even so, we processed a BN-PAGE-MS sample explicitly for colorimetric quantification (Figure S1) and found colorimetric quantifications to be more reasonably accurate. Each well, the product of peptides digested from one slice of gel that was sliced into pieces, was analyzed as one fraction. Each fraction was separated by LC on a Vanquish Neo (Thermo Fisher Scientific) on a reversed-phase capillary column (75 µm I.D., 360 µm O.D.) made in-house with pulled nanoESI emitters. The column (hereafter, uHP C18), made from bare fused silica capillary, was packed to 40 cm with BEH C18 particles (1.7 µm diameter, 130 Å pore size; Waters) at 30,000 psi using a custom high-pressure packing station.^22^

LC separation applied mobile phases A (0.1% FA in water) and B (80% ACN, 0.1% FA) at 0.3 µL/min flow rate. Mobile phase B was increased linearly from 0-12% in 2 minutes, further increased with a concave-up curve (Thermo curve type 6) to 60% in 30 minutes, then increased to 100% in 0.1 minutes, after which mobile phase B remained at 100% for 7 minutes to wash the column.

Each fraction of the three technical replicates, A, B, and C, for comparisons between volume-based and mass-based injection strategies was injected onto the LC twice: once a 2 µL volume-based injection, and then a mass-based injection targeting the mean mass of the corresponding volume-based injections across fractions of a replicate. The mass targets were 119 ng in replicate A, 142 ng in B, and 109 ng in C, reported as a mean of approximately 120 ng across the three replicates. Each fraction of the sample to evaluate higher loading mass-based injections was loaded at 200 ng target mass.

Eluent was directly analyzed on an Orbitrap Astral Zoom (Thermo Fisher). MS^1^ spectra were collected in the Orbitrap at 240,000 resolving power, scan range 380-980 m/z, 56% RF lens, 500% normalized AGC target with 5,000,000 absolute AGC value, 5 ms maximum injection time, and positive polarity. DIA MS^2^ scans were collected in the Astral Zoom mass analyzer at a 2 m/z isolation window with 0 m/z window overlap, 25% normalized HCD collision energy, scan range 150-2000 m/z, 56% RF lens, 500% normalized AGC target with 50,000 absolute AGC value, 3 ms maximum injection time with pre-accumulation on, and positive polarity.

### Data processing and filtration

Raw files were converted to HTRMS (Biognosys HTRMS Converter) to streamline processing by Spectronaut version 21.0.260609.94842 (Biognosys).^23^ HTRMS files were processed by directDIA Analysis,^24^ searched against the *Bos taurus* (UP000009136) UniProt reference proteome (downloaded March 17, 2026 with 51,509 entries, including unreviewed entries) with the following changes from factory defaults: “Calibrate from Empirical RT” turned on; the Precursor PEP Cutoff lowered from 0.2 to 0.01; the Protein Qvalue Cutoff (Run) lowered from 0.05 to 0.01; the Protein PEP Cutoff lowered from 0.75 to 0.01; and “Cross-Run Normalization” turned off. Spectronaut output of protein group identifications and quantifications per fraction were further filtered using Python 3.9. For simplicity, each precursor was labeled with only the gene for which it presented the highest abundance per fraction.

### iRT-based normalization of fraction quantities

With consistent iRT peptide^17^ concentration per fraction, iRT signal was used to correct protein quantities for fraction-to-fraction variation in injections and instrument response. iRT peptide areas were extracted in Skyline (version 26.1.0.057)^25^ and exported as normalized area per peptide per fraction. For each replicate, the following steps were applied to the volume-based and mass-based series together. Only peptides that were present in both volume-based and mass-based injections of a replicate were used for analysis. For each retained peptide, a reference intensity was defined as the median of its area across all fractions of both series. In each fraction, the area of each peptide was divided by that peptide’s reference, and the median of these ratios across peptides was taken as the fraction’s iRT factor; a factor of 1 therefore corresponds to the typical iRT response of that replicate. Fractions with an iRT factor below 0.05 were considered to have unreliable iRT signal and were excluded from normalized quantities rather than scaled up. Finally, summed protein group quantities per protein per fraction were divided by the fraction’s iRT factor.

### Bovine gene to human ortholog mapping

As annotation databases such as MitoCarta3.0^26^ are curated with human gene symbols, bovine protein groups were mapped to their human orthologs before annotation. A gene-level orthology table was built in three steps: first, all reviewed and unreviewed UniProt entries for Homo sapiens (taxon 9606) and Bos taurus (taxon 9913), with their Ensembl cross-references, were downloaded from the UniProt REST API (February 16, 2026).^27^ Second, UniProt accessions were mapped to Ensembl gene IDs, NCBI Entrez GeneIDs and gene symbols with the biomaRt R package (R version 4.4.1; Ensembl release 115),^28,29^ and entries without an Entrez GeneID were discarded. Third, human-bovine ortholog pairs were taken from the NCBI Gene orthologs file (gene_orthologs, downloaded February 9, 2026), restricted to pairs in which both GeneIDs mapped to a UniProt entry in the previous step, and joined to the gene symbols of both species. The resulting table contained 15,896 human genes with at least one bovine ortholog. One-to-many relationships were retained, so that a bovine gene with several human orthologs would map to all of them.

### Mitochondrial annotations

The genes (PG.Genes) field of each Spectronaut protein group was split on semicolons so that every gene in a group was considered. Bovine symbols were joined to the orthology table and then to MitoCarta3.0 by human symbol; genes absent from the orthology table or from MitoCarta were dropped at this step, and the proportion of bovine symbols present in the orthology table was recorded for each sample. Where a gene matched several rows after joining, the row with the highest protein group quantity was kept per gene and fraction for the BN-PAGE samples, and per gene for the unfractionated BHM sample. OXPHOS membership was assigned from the MitoCarta3.0 MitoPathways annotation; a gene was assigned to one of complexes I-V or classified as non-OXPHOS.

### Peak detection and protein complex annotations

From protein group quantifications of the BN-PAGE-MS loaded at 200 ng per fraction, profiles of intensity per fraction were constructed with imputation replacing null values with 0.0001 per protein group identified. Peaks were called in each profile with the find_peaks function of SciPy 1.13.1,^30^ requiring a peak height of at least 10% and a topographic prominence of at least 5% of the profile’s maximum. Each peak was recorded with its fraction number and height, and a protein group could contribute more than one peak when it occurred in several distinct fractions. For labelling, each protein group was assigned a single gene: where several genes were listed, the first gene with a MitoCarta3.0 annotation was chosen, otherwise the first gene listed. The assigned bovine gene was mapped to its human ortholog through the orthology table described above, with unmapped genes retained under their bovine symbol and labeled as non-mitochondrial.

Protein complexes were identified by protein peaks co-occurring in the same fraction. Based on human ortholog gene symbols, these were annotated with CORUM version 5.3^31^ (downloaded October 8, 2026). Only complexes that listed both a purification method and a PubMed identifier were retained. Subunit lists were taken from the CORUM gene-name field, and complexes that were low abundance (<30^th^ abundance percentile) and had >75% coverage of three or more subunits were selected for further analysis. These complexes were further filtered for literature support and data quality, the latter determined by quality of subunit co-migration across fractions. This left nine remaining complexes for further analyses. Expected molecular weight of the complexes was calculated from UniProt sequence-predicted mass for each complex. Expected fraction of occurrence was calculated through exponential regression of known BHM OXPHOS complex sizes^9^ against the fractions at which these complexes peaked in abundance. The equation describing the relationship between complex size (y) and fraction of occurrence (x) was defined by y=7142.6e^-0.098x^ with R^2^=0.9931.

## Results and Discussion

### Normalization strategy for mass-based injection of BN-PAGE-MS fractions

Capillary nLC-MS/MS peptide analysis achieves the best result when each injection delivers the optimal peptide mass to the instrument.^32,33^ That is, dynamic range of MS analysis is maximized and peptides from lower-abundance proteins become detectable. The varied darkness of Coomassie stain on a BN-PAGE gel lane reveals highly variable protein content across the length of the lane, and thus the gel slices have highly variable total protein mass (**Figure 1A**). We quantify this variability in **Figure 1B**, where one can observe total protein mass varies by more than 100-fold from slice to slice. Conventional BN-PAGE fraction analysis by MS experiments load a constant volume of digested peptides from each fraction,^5,6^ and therefore, pass along this high degree of variability to the nLC-MS/MS instrument. Given our experience with proteome analysis, we tested the hypothesis that loading each fraction at a constant, MS-optimal mass, rather than at the conventional constant volume, should detect more proteins per slice – potentially mapping more complexes across the lane – or should at minimum improve quantitative figures of merit.

**Figure 1.**
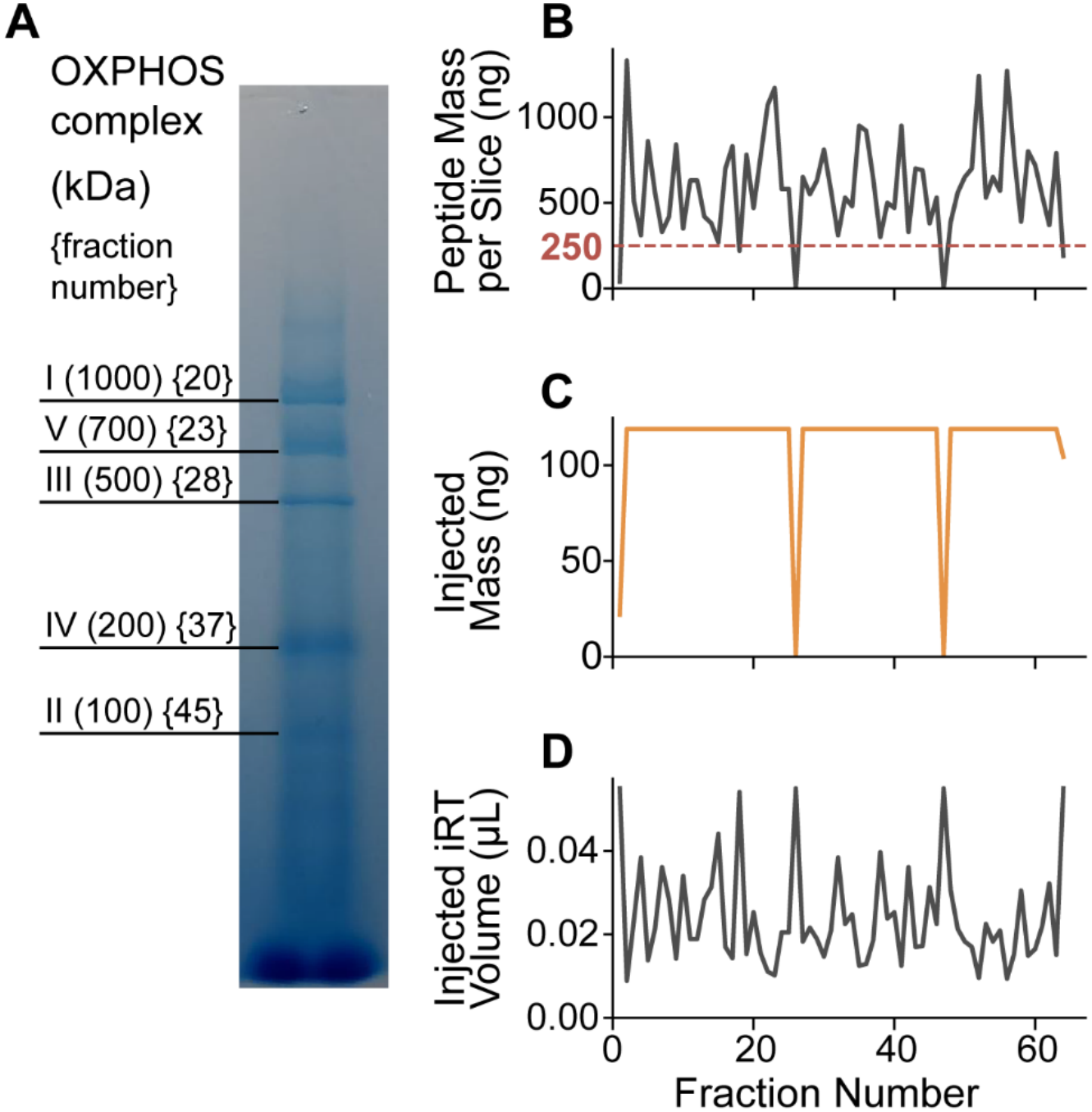
Illustration of mass-based injection scheme. **(A)** Through BN-PAGE, Coomassie stains size-separated native proteins blue. Abundant protein complexes are visible on the gel as dark bands. In bovine heart mitochondria, these represent oxidative phosphorylation complexes I-V. **(B)** The summed mass of peptides per BN-PAGE-MS fraction varies by orders of magnitude above and below the optimal loading mass of 250 ng (red dotted line) on the Orbitrap Astral Zoom. **(C)** With synthetic peptide (iRT) spike-ins, most fractions can be injected at constant mass, with certain exceptions that lack sufficient peptide mass. **(D)** iRT spike-ins of fractions injected at near-constant mass are loaded inversely proportionate to peptide mass per fraction, facilitating normalization between fractions injected at variable volume.

Constant-mass loading, however, raises a concern that once peptides derived from every slice are injected at the same mass, it will be difficult to compare protein abundances across slices. To circumvent this issue, we spiked 11 synthetic internal-standard peptides (iRT peptides) into every fraction at a constant 1:100 ratio of peptide to sample volume. We illustrated our mass-based approach with a sample loaded at 120 ng target mass per fraction; this was replicate A from our comparisons between volume-based and mass-based injections, where target mass was set below the optimal 250 ng to preserve limited peptide mass per fraction for paired comparisons from the same sample. Here, injections held peptide mass nearly constant, excepting fractions with too little sample to reach the target (**Figure 1C**), while the co-injected iRT signal varied in inverse proportion to each fraction’s total peptide mass (**Figure 1D**). Normalizing each fraction’s protein group intensities to the median intensity of its 11 iRT peptides, relative to the median iRT intensity across all fractions, therefore restores the original distribution of protein quantities across the lane (**Figures 2, S1**).

**Figure 2.**
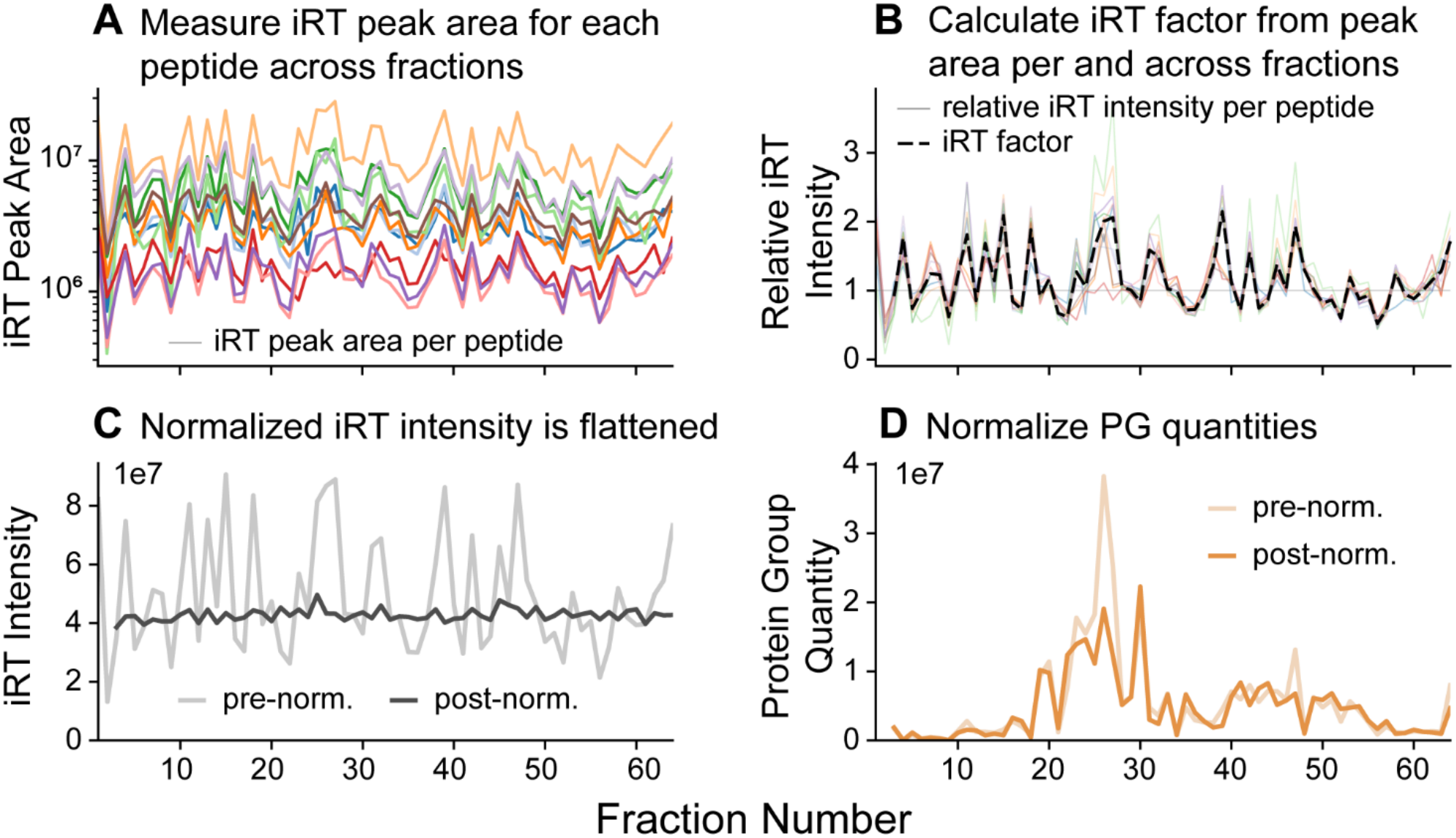
Normalization scheme to synthetic peptide (iRT) spike-ins. **(A)** iRT peak areas for each of 11 iRT sequences (A_pep_) per fraction (A_pep,frac_) are extracted from Skyline. **(B)** The ratio of A_pep,frac_ to the median iRT peak area for each peptide across fractions (median(A_pep_) = Ã_pep_) is defined as A_pep,frac_ / Ã_pep_. iRT factor per fraction (F_frac_) is calculated from the median of A_pep,frac_ / Ã_pep_ across peptides (F_frac_ = median_pep_(A_pep,frac_ / Ã_pep_)). **(C)** Pre-normalization (pre-norm.) summed iRT intensity per fraction (Σ A_pep,frac_) normalized by F_frac_ yields flattened values ((ΣA_pep,frac_) / F_frac_). With sample peptides resuspended with constant concentrations of iRT per fraction, this post-normalization (post-norm.) flattening better reflects constant sample volume and variable sample mass across pre-injection fractions. **(D)** Protein group (PG) quantities per fraction (Q_frac_) are normalized for downstream analysis by iRT factor per fraction 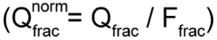.

Every iRT peptide was first assigned a reference intensity – the median of its signal across all fractions of a replicate – and each fraction then received an iRT factor: the median ratio of its 11 iRT intensities to those references, such that a factor of 1 corresponds to the replicate’s typical spike-in response. Fractions with an iRT factor below 0.05 were filtered for too little reliable spike-in signal and excluded, although all fractions across our samples ultimately exceeded this threshold. Dividing each fraction’s protein group intensities by its iRT factor converts a series of near-constant-mass injections back into the lane’s true distribution of protein mass; this was demonstrated by summed iRT intensity per fraction normalized by iRT factor, which indeed flattened to reflect constant iRT concentrations across pre-injection fractions (**Figure 2C**). What remains is to show that this reconstruction is faithful – that a mass-based, iRT-normalized experiment reproduces everything the established volume-based approach measures. We turn to that comparison next.

### Mass-based injection reproduces volume-based results at matched load

Before exploiting the central advantage of mass-based loading – the freedom to raise every fraction toward the optimal mass – we first interrogated what would be lost by our alternative strategy. To test whether mass-based injection with iRT normalization would reproduce the established volume-based approach at matched load, we performed BN-PAGE-MS of BHM in triplicate. Each fraction of each BHM sample (64 fractions per sample) was injected onto nLC-MS/MS twice: once for the volume-based approach, and once for the mass-based approach. For comparison between injection strategies, the constant volume and target mass for each replicate were chosen so that the mean mass injected per strategy was as high as possible while identical within a replicate, to best capture differences in quantification between strategies (**Table S1**). The maximum quantity of BHM per sample for high-resolution PAGE – and thus high-resolution BN-PAGE-MS – is 25 µg; divided between 64 fractions, this leaves limited sample per injection. This limitation held the mean injection mass tested across both strategies to 120 ng, far below the optimal 250 ng. This 120 ng ceiling was intrinsic to the matched design: the only way to raise a constant-volume series’ mean load would be to inject more of every fraction, which would have pushed injections from protein-rich fractions far past the optimum. The comparison therefore had to proceed at the volume-based method’s own mean – a constraint mass-based loading does not share, as we exploit below.

To address the key concern of preserving fraction-to-fraction variation in sample mass through mass-based as opposed to volume-based injections, we analyzed pre- and post-normalization protein quantifications across fractions between injection strategies and replicates. While pre-normalization quantification profiles varied between injection strategies (**Figures 3, S2**), post-normalization profiles were near-identical between injection strategies within replicates (**Figure 3**), emphasizing the effectiveness of our normalization strategy.

**Figure 3.**
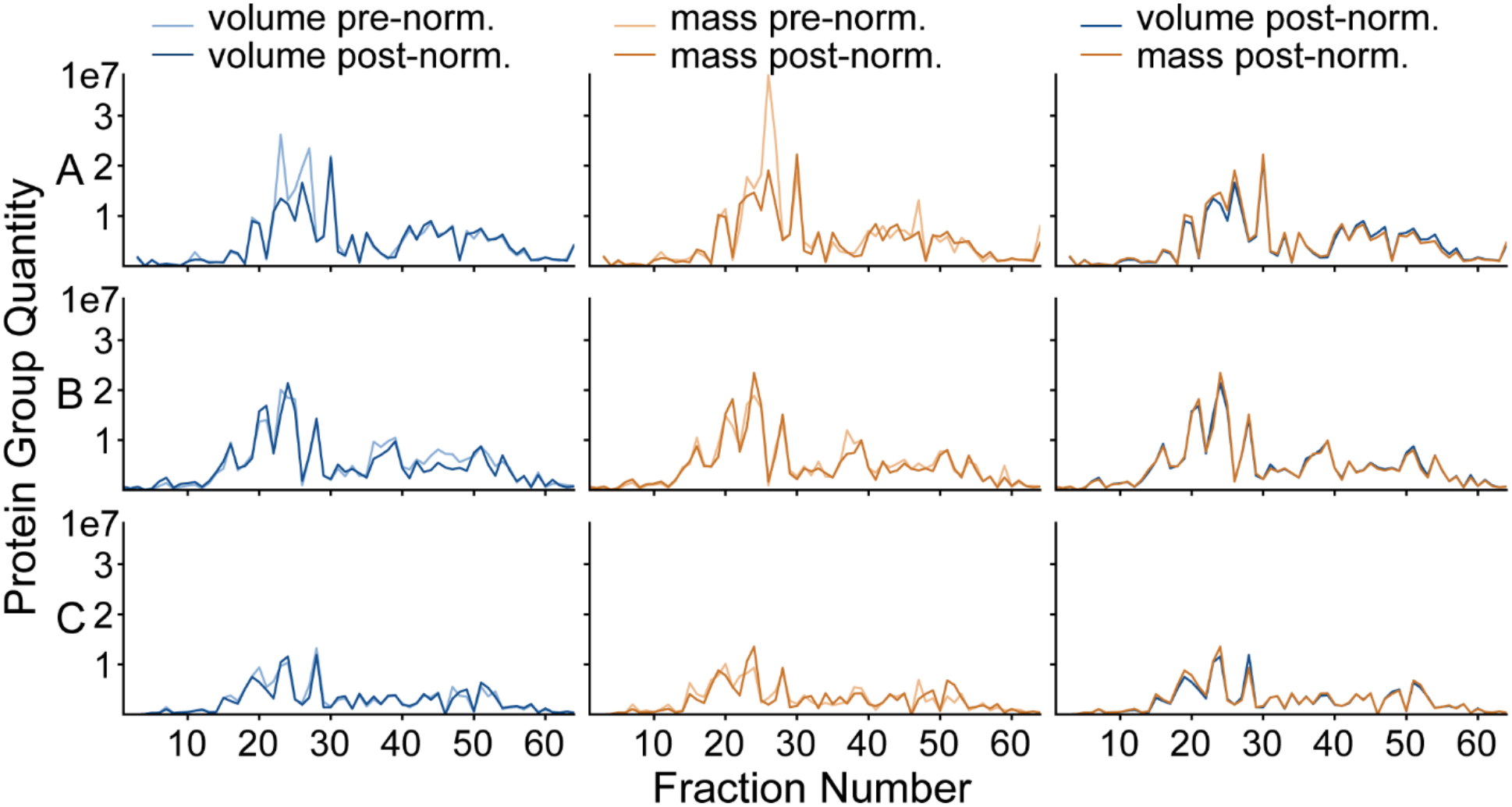
Volume-based and mass-based injection strategies are equivalent post-normalisation. Protein Group Quantities, unitless intensities output by Spectronaut analysis, are traced across BN-PAGE-MS fractions to show abundance profiles. Within each of technical replicates A, B, and C, pre-normalisation (pre-norm.) and post-normalisation (post-norm) abundance profiles are compared for volume-based and mass-based injection strategies. Volume-based and mass-based profiles post-normalisation largely overlap.

To benchmark volume-based and mass-based strategies, results from both methods were compared against an unfractionated BHM (neat) sample injected at the optimal 250 ng. This sample can provide an inventory of the proteins within the BHM; however, it does not allow one to infer complexes. Volume-based and mass-based strategies both yielded approximately 70,000 unique peptides identified per replicate, compared with 100,000 for the neat sample (**Figure 4B**). Because peptide identifications scale with the peptide mass delivered to the instrument, the shortfall at these 120 ng loads was expected;^34^ the agreement between the two strategies further confirms that their mean loads were well matched. These trends carried through to unique protein groups (**Figure 4C**): 3,907 ± 180 for volume-based injections, 4,006 ± 412 for mass-based injections, and 5,837 for the neat sample. Of these, 20.6 ± 0.7% of volume-based, 20.2 ± 1.8% of mass-based, and 15.3% of neat identifications were mitochondrial. Oxidative phosphorylation (OXPHOS) complexes are high-abundance and well-established mitochondrial proteins, particularly in BHM,^18,19^ and are thus a useful metric for evaluating biologically accurate complexome coverage; volume-based and mass-based injections captured 77.6 ± 1.2% and 77.2 ± 1.5%, respectively, of MitoCarta-annotated OXPHOS complex components (**Figure 4D**).^26^ Injection of the neat sample captured 81.2% of OXPHOS components. Counter to the field’s volume-based consensus approach, mass-based injections provided similar results, but with what we will argue is the added advantage of allowing greater input of low-abundance fractions and our hypothesised detection of complexes that might otherwise be missed.

**Figure 4.**
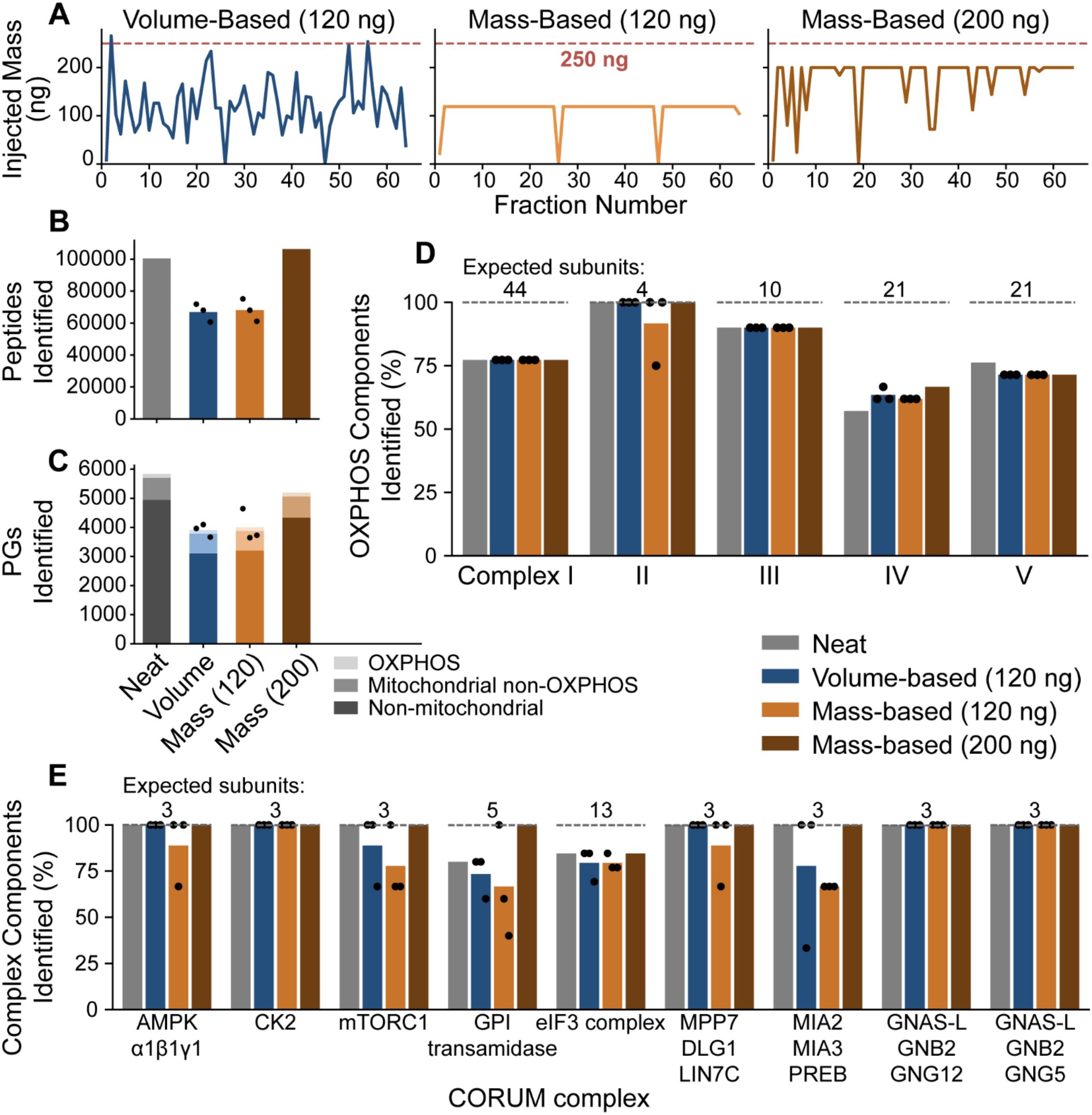
Mass-based injections allow higher loading mass and thus increased complexome coverage. **(A)** Injected mass across fractions illustrated: volume-based and mass-based injections were loaded at mean 120 ng per fraction onto the LC-MS/MS, short of the 250 ng optimum. Mass-based injections were also loaded closer to the optimum at (200 ng), which is possible without over-loading due to relatively consistent mass loaded per fraction. **(B)** Peptide identifications and **(C)** non-mitochondrial, mitochondrial non-oxidative phosphorylation (OXPHOS), and OXPHOS protein group (PG) identifications compared between unfractionated bovine heart mitochondria (neat), 120 ng volume-based and mass-based injections, and 200 ng mass-based injections. **(D)** Percentage of MitoCarta-annotated OXPHOS Complexes I-V components and **(E)** CORUM-annotated low-abundance complex components identified by neat, 120 ng volume-based and mass-based injections, and 200 ng mass-based injections.

### Loading nearer the optimal mass increases proteomic depth

Having established that the two strategies are interchangeable at matched load, we next exploited the central advantage of the mass-based strategy: the freedom to load every fraction at or near the optimal mass, where constant-volume loading under- or over-loads most fractions (**Figure 1A**). Freed from matching a volume-based series, we injected 64 fractions of a BHM sample at a 200 ng target mass (**Figure 4A**); few BN-PAGE-MS fractions contain enough peptide to reach the optimal 250 ng, so we chose 200 ng as the target that maximized loading mass while leaving most fractions with sufficient sample to inject at constant mass.

As expected of injection mass closer to the optimal, 200 ng mass-based injections outperformed both 120 ng injection strategies (**Figure 4B**): >100,000 unique peptides identified, as opposed to approximately 70,000 by the two 120 ng strategies, and 5,191 unique protein groups, as opposed to 3,907 ± 180 by 120 ng volume-based and 4,006 ± 412 by mass-based injections. Comparing the 200 ng mass-based injections to the neat sample was less intuitive: 250 ng loading should outperform 200 ng, but complex unfractionated samples typically achieve less proteomic depth than simpler fractionated samples. Ultimately, 200 ng injections gave approximately 6,000 more unique peptide identifications than the neat sample, but 646 fewer protein groups. Injections at 200 ng also recovered more mitochondrial proteins than either 120 ng strategy, though fewer than the neat sample. The mitochondrial share of identifications declined as overall depth increased – from ∼20% at 120 ng to 17% at 200 ng and 15% for the neat sample – as deeper analyses recover proportionally more non-mitochondrial background.

### Deeper loading extends coverage of low-abundance complexes

To determine whether increased protein identifications led to increased complexome coverage, we first compared coverage of OXPHOS complexes, finding that 200 ng injections identified 79% OXPHOS subunits, more than 120 ng injections but fewer than the neat injection. Beyond the high-abundance, well-established OXPHOS complexes, however, we sought to characterize low-abundance complexes that require further study, even including non-mitochondrial complexes that might contaminate these crude mitochondria preparations. To identify all literature-validated complexes in the 200 ng-injection BHM sample, we applied CORUM annotations to our protein identification data.^31^ We chose to highlight protein complexes from peaks that met the following criteria: lower than 30th abundance percentile, more than three subunits, all of which were captured, and from peaks identified in different fractions. We further filtered these complexes by verifying literature support and then data quality, retaining only complexes that showed compelling subunit co-migration (**Figure S3**).

From this search, we identified AMPK α1β1γ1, protein kinase CK2, mTORC1, GPI transamidase (GPI-T), eIF3, MPP7-DLG1-LIN7C, MIA2-MIA3-PREB, and two variants of heterotrimeric G protein complexes (**Table S2**). AMP-activated protein kinase AMPK regulates key metabolic pathways in several tissues,^35^ comprising a catalytic α subunit and regulatory β and γ units, each with their own isoforms.^36^ Protein kinase CK2 likewise broadly phosphorylates targets to regulate cellular functions, comprising two catalytic α or α’ subunits and two regulatory β subunits;^37^ notably, CK2 may assemble with only α, α’, or one of each subunit. Similarly, mammalian TOR complex 1 mTORC1 regulates cell growth through the kinase activity of its core component TOR.^38^ Glycosylphosphatidylinositol (GPI) transamidase is not a kinase, but also a regulatory agent, driving cellular functions by anchoring proteins at cell surfaces;^39,40^ although the core subunit Pigu was absent from our complex-identifying analyses (**Figures 4E, S3; Tables S2-S3**), it was found in our raw data, suggesting overly stringent filtering in our computational pipeline. Heterotrimeric G proteins, comprising combinations of α, β, and γ isoforms, interact with receptors to activate signaling that drives cellular functions.^41,42^ In other bovine tissues, subunit β_2_ binds most γ subunits including γ_5_ and γ_12_, while β_4_ selectively binds γ_5_ and γ_12_;^43^ interestingly, we also capture these β_4_ complexes, but at higher abundances (>50^th^ percentile) that filtered them out of these low-abundance analyses. In addition to these regulatory complexes, initiation factor eIF3 is key to eukaryotic protein synthesis;^44^ as with Pigu, core subunits were absent from our complex-identifying analyses but found in our raw data. Similarly functional rather than regulatory, Dlg1 is a highly conserved protein that facilitates cell polarity at cell-cell tight junctions, and has been established to bind Mpp7_and Lin7c to localize to cell junctions.^45,46^ The MIA2-MIA3-PREB complex, better known as cTAGE5-TANGO1-Sec12, exports collagen from the ER.^47,48^ Though these complexes were larger than anticipated based on sequence-estimated molecular weight (**Table S3**), the regulatory roles among these complexes suggest interactions with other proteins perhaps not yet characterized by CORUM.

Some of these complexes were likely low abundance on account of being non-mitochondrial. Our sample was nominally isolated mitochondria, but most mitochondria isolated with standard differential centrifugation approaches contain a significant amount of contaminating non-mitochondrial material. However, we observed in our analyses that these low abundance complexes were higher abundance in other fractions (**Figure S3**). While the detection of noise or contamination is certainly possible and highlights the necessity of biochemical validations for complexome profiling-defined complexes, our ability to detect low-abundance instances of protein complexes may lend itself to the detection of transient interactions or less stable supercomplexes, opening the door to applications previously minimally explored by BN-PAGE-MS. Notably, 200 ng mass-based injections captured subunits of these low-abundance complexes as well as or better than both the 120 ng injections and the neat sample (**Figure 4E**). This is where the mass-based strategy bears fruit: at low abundance, the additional load delivered to every fraction translates directly into complex subunits that could otherwise escape detection.

## Conclusions

We show that the standard volume-based injection strategy used for BN-PAGE-MS fractions sacrifices complexome depth for quantifications that reflect biological complex size distribution. The mass-based approach we describe here, with normalization to spiked-in synthetic peptides (iRT), is interchangeable with the volume-based approach at matched mean mass in analytical metrics such as unique peptide and protein group identifications, and in biological metrics such as complex component identifications of both high- and low-abundance complexes. More importantly, because constant-mass loading is not tethered to the volume-based mean, it allowed us to raise every fraction toward the instrument optimum, adding roughly 1,200 protein groups and the subunits of complexes that lower loads missed. To facilitate future evaluations and optimizations of BN-PAGE-MS, however, we are currently testing alternate means of sample preparation, such as alternative digestion strategies, that might increase BN-PAGE-MS peptide yield – our neat and higher loading mass data show that, unsurprisingly, increased loading mass on the LC-MS/MS is key to increasing complexome depth.

The key question provoked by these data is whether the injection strategy we have introduced is worth the additional effort. While we increase complexome depth, for instance, we do so by only a few subunits per low-abundance complex, and some low-abundance complexes receive full coverage even at low-loading volume-based injections. This affirms that the volume-based injection strategy currently used can adequately characterize most complexes, which is why BN-PAGE-MS is already established as a complexome profiling standard. Even so, the additional cost and effort of our spike-in-normalized, mass-based strategy is negligible compared to that of BN-PAGE-MS. Furthermore, should the cost of synthetic spike-ins be prohibitive, any quantifiable spike-in should also function as a normalization factor; our use of BHM prevented us from using any bovine protein-containing spike-in that might contaminate our data, but not all samples are so limited.

Ultimately, we recommend this injection strategy for general BN-PAGE-MS, and particularly deep complexome profiling where maximal subunit coverage is the objective. For instance, our coverage of low-abundance regulatory kinases and GPI transamidase highlights that low-abundance complexes can still be highly impactful to cellular function. Moreover, our identification of other low-abundance instances of higher abundance complexes highlights the potential of sensitive complexome profiling for the detection of transient or dynamic complex interactions. To achieve the greatest depth possible, it is essential to inject as close to the optimal loading mass as possible. In addition, this method should be applicable to other size-separated complexome profiling techniques, where nLC-MS/MS is preceded by size-exclusion chromatography or ultracentrifugation.^6,8^ Overall, we believe that this mass-based injection strategy with spike-ins promises valuable insights into protein complexes previously invisible to complexome profiling.

## Supporting Information

Supplemental Figures S1-S3, Supplemental Tables S1-S3 attached below.

## Author Contributions

J.D., K.A.O., J.A.S., and J.J.C. planned the project. J.D., V.C.L., and M.P.S. prepared samples and collected data. J.D. and B.J.A. performed data analysis. J.D., K.A.O., J.A.S., and J.J.C. wrote and edited the manuscript.

## Notes

J.J.C. is a consultant for Thermo Fisher Scientific, on the scientific advisory board for Seer, and a founder of CeleramAb Inc.

## Acknowledgments

The authors thank Felicia Deng of the Jing Fan lab at the Morgridge Institute for Research for BN-PAGE-MS protocols. We also thank Matthias Gstaiger at the Department of Biology of Swiss Federal Institute of Technology Zurich, Switzerland, for providing the schematics for the custom gel-slicer used to collect data. This work was supported by the National Institute of General Medical Sciences of the National Institutes of Health (RM35GM118110 to J.J.C.). During the preparation of this work, the authors used Gemini (Google) and Claude (Anthropic) to assist in writing Python scripts for data analysis, and Claude to assist with drafting and editing portions of the manuscript text. The authors reviewed, verified, and edited all AI-assisted code, analyses, and text, and take full responsibility for the content of this publication.

