## Supplemental Materials for "MASS-BASED INJECTION STRATEGY FOR INCREASING NATIVE PAGE COMPLEXOME PROFILING DEPTH"

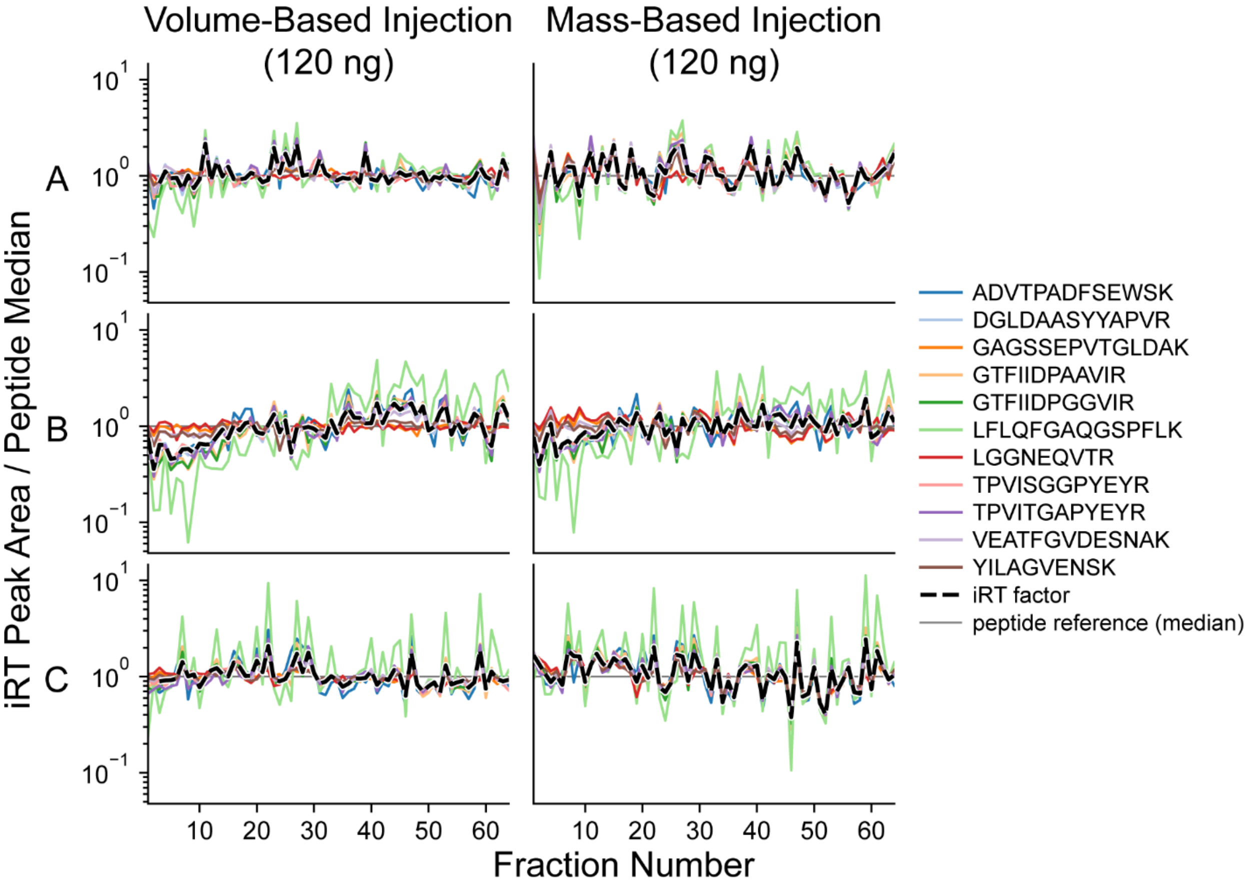



**Figure S1. Synthetic (iRT) peptides vary in intensity.** We calculate the iRT factor for normalization from median values because the median is less influenced by extreme variation than other descriptions of the average. The peptide reference at 1 indicates whether a peptide is more abundant (above the reference) or less abundant (below) in a given fraction compared to every other fraction in which said peptide is present. Variations in synthetic peptide intensity follow sample-specific trends, and certain peptides are more prone to variation than others.

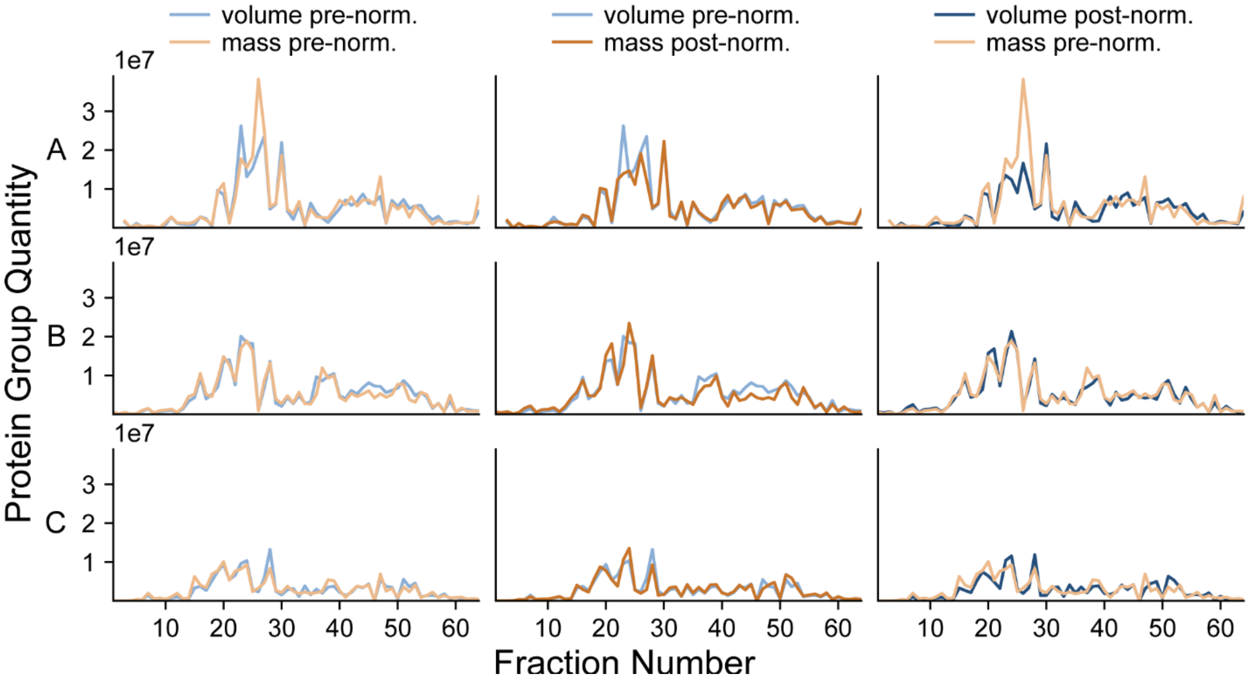


**Figure S2. Volume-based and mass-based injection strategies are more poorly matched in abundance profiles before normalization.** Notably, the field of complexome profiling does not apply spike-in normalization to its volume-based normalization; the most practical comparison between our mass-based injection strategy and the field’s standard approach is thus that of the pre-normalization (pre-norm.) volume-based strategy against the post-normalization (post-norm.) mass-based strategy. The variations in these profiles raise the question of the role of spike-in normalization in reproducibility of BN-PAGE-MS.

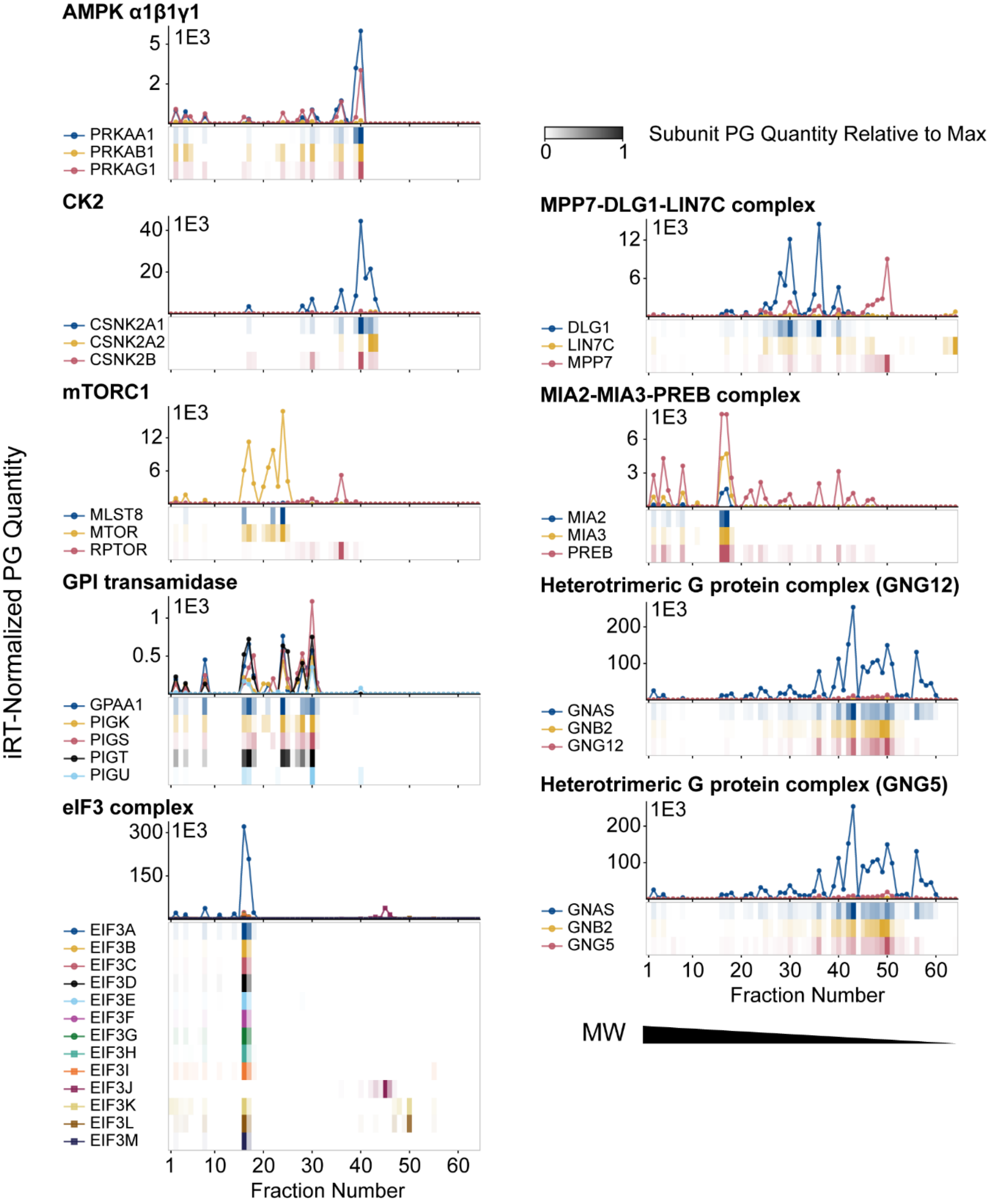



**Figure S3. Our mass-based approach shows co-migration between detected subunits of low abundance CORUM-identified protein complexes.** For each subunit shown here, traces show iRT-normalized protein group (PG) quantity across fractions, while heatmaps show iRT-normalized PG quantity at each fraction as a fraction of the subunit’s maximum iRT-normalized PG quantity. Fraction 1 contains the highest molecular weight (MW) complexes and fraction 64 the smallest.

**Table S1. LC-MS/MS sample filenames, concentrations, and volume and mass injected for each replicate of the volume vs mass comparisons and the higher-mass 200 ng injection sample.**

| Name | Fraction Number | Peptide Concentration (ng/uL) | Volume Injected (uL) | Mass Injected (ng) |
| --- | --- | --- | --- | --- |
| 20260906_jd_bnpagems_g007_a_cvol_f01 | 1 | 4 | 2.00 | 8 |
| 20260906_jd_bnpagems_g007_a_cvol_f02 | 2 | 133 | 2.00 | 266 |
| 20260906_jd_bnpagems_g007_a_cvol_f03 | 3 | 51 | 2.00 | 102 |
| 20260906_jd_bnpagems_g007_a_cvol_f04 | 4 | 31 | 2.00 | 62 |
| 20260906_jd_bnpagems_g007_a_cvol_f05 | 5 | 86 | 2.00 | 172 |
| 20260906_jd_bnpagems_g007_a_cvol_f06 | 6 | 56 | 2.00 | 112 |
| 20260906_jd_bnpagems_g007_a_cvol_f07 | 7 | 33 | 2.00 | 66 |
| 20260906_jd_bnpagems_g007_a_cvol_f08 | 8 | 42 | 2.00 | 84 |
| 20260906_jd_bnpagems_g007_a_cvol_f09 | 9 | 84 | 2.00 | 168 |
| 20260906_jd_bnpagems_g007_a_cvol_f10 | 10 | 35 | 2.00 | 70 |
| 20260906_jd_bnpagems_g007_a_cvol_f11 | 11 | 63 | 2.00 | 126 |
| 20260906_jd_bnpagems_g007_a_cvol_f12 | 12 | 63 | 2.00 | 126 |
| 20260906_jd_bnpagems_g007_a_cvol_f13 | 13 | 42 | 2.00 | 84 |
| 20260906_jd_bnpagems_g007_a_cvol_f14 | 14 | 38 | 2.00 | 76 |
| 20260906_jd_bnpagems_g007_a_cvol_f15 | 15 | 27 | 2.00 | 54 |
| 20260906_jd_bnpagems_g007_a_cvol_f16 | 16 | 70 | 2.00 | 140 |
| 20260906_jd_bnpagems_g007_a_cvol_f17 | 17 | 83 | 2.00 | 166 |
| 20260906_jd_bnpagems_g007_a_cvol_f18 | 18 | 22 | 2.00 | 44 |
| 20260906_jd_bnpagems_g007_a_cvol_f19 | 19 | 78 | 2.00 | 156 |
| 20260906_jd_bnpagems_g007_a_cvol_f20 | 20 | 47 | 2.00 | 94 |
| 20260906_jd_bnpagems_g007_a_cvol_f21 | 21 | 77 | 2.00 | 154 |
| 20260906_jd_bnpagems_g007_a_cvol_f22 | 22 | 107 | 2.00 | 214 |
| 20260906_jd_bnpagems_g007_a_cvol_f23 | 23 | 117 | 2.00 | 234 |
| 20260906_jd_bnpagems_g007_a_cvol_f24 | 24 | 58 | 2.00 | 116 |
| 20260906_jd_bnpagems_g007_a_cvol_f25 | 25 | 58 | 2.00 | 116 |

| | | | | |
|---|---|---|---|---|
| 20260906_jd_bnpagems_g007_a_cvol_f26 | 26 | 0 | 2.00 | 0 |
| 20260906_jd_bnpagems_g007_a_cvol_f27 | 27 | 65 | 2.00 | 130 |
| 20260906_jd_bnpagems_g007_a_cvol_f28 | 28 | 55 | 2.00 | 110 |
| 20260906_jd_bnpagems_g007_a_cvol_f29 | 29 | 63 | 2.00 | 126 |
| 20260906_jd_bnpagems_g007_a_cvol_f30 | 30 | 81 | 2.00 | 162 |
| 20260906_jd_bnpagems_g007_a_cvol_f31 | 31 | 57 | 2.00 | 114 |
| 20260906_jd_bnpagems_g007_a_cvol_f32 | 32 | 31 | 2.00 | 62 |
| 20260906_jd_bnpagems_g007_a_cvol_f33 | 33 | 53 | 2.00 | 106 |
| 20260906_jd_bnpagems_g007_a_cvol_f34 | 34 | 48 | 2.00 | 96 |
| 20260906_jd_bnpagems_g007_a_cvol_f35 | 35 | 95 | 2.00 | 190 |
| 20260906_jd_bnpagems_g007_a_cvol_f36 | 36 | 92 | 2.00 | 184 |
| 20260906_jd_bnpagems_g007_a_cvol_f37 | 37 | 64 | 2.00 | 128 |
| 20260906_jd_bnpagems_g007_a_cvol_f38 | 38 | 30 | 2.00 | 60 |
| 20260906_jd_bnpagems_g007_a_cvol_f39 | 39 | 50 | 2.00 | 100 |
| 20260906_jd_bnpagems_g007_a_cvol_f40 | 40 | 47 | 2.00 | 94 |
| 20260906_jd_bnpagems_g007_a_cvol_f41 | 41 | 95 | 2.00 | 190 |
| 20260906_jd_bnpagems_g007_a_cvol_f42 | 42 | 33 | 2.00 | 66 |
| 20260906_jd_bnpagems_g007_a_cvol_f43 | 43 | 70 | 2.00 | 140 |
| 20260906_jd_bnpagems_g007_a_cvol_f44 | 44 | 69 | 2.00 | 138 |
| 20260906_jd_bnpagems_g007_a_cvol_f45 | 45 | 38 | 2.00 | 76 |
| 20260906_jd_bnpagems_g007_a_cvol_f46 | 46 | 53 | 2.00 | 106 |
| 20260906_jd_bnpagems_g007_a_cvol_f47 | 47 | 0 | 2.00 | 0 |
| 20260906_jd_bnpagems_g007_a_cvol_f48 | 48 | 39 | 2.00 | 78 |
| 20260906_jd_bnpagems_g007_a_cvol_f49 | 49 | 56 | 2.00 | 112 |
| 20260906_jd_bnpagems_g007_a_cvol_f50 | 50 | 65 | 2.00 | 130 |
| 20260906_jd_bnpagems_g007_a_cvol_f51 | 51 | 70 | 2.00 | 140 |
| 20260906_jd_bnpagems_g007_a_cvol_f52 | 52 | 124 | 2.00 | 248 |

| | | | | |
|---|---|---|---|---|
| 20260906_jd_bnpagems_g007_a_cvol_f53 | 53 | 53 | 2.00 | 106 |
| 20260906_jd_bnpagems_g007_a_cvol_f54 | 54 | 65 | 2.00 | 130 |
| 20260906_jd_bnpagems_g007_a_cvol_f55 | 55 | 57 | 2.00 | 114 |
| 20260906_jd_bnpagems_g007_a_cvol_f56 | 56 | 127 | 2.00 | 254 |
| 20260906_jd_bnpagems_g007_a_cvol_f57 | 57 | 78 | 2.00 | 156 |
| 20260906_jd_bnpagems_g007_a_cvol_f58 | 58 | 39 | 2.00 | 78 |
| 20260906_jd_bnpagems_g007_a_cvol_f59 | 59 | 80 | 2.00 | 160 |
| 20260906_jd_bnpagems_g007_a_cvol_f60 | 60 | 72 | 2.00 | 144 |
| 20260906_jd_bnpagems_g007_a_cvol_f61 | 61 | 54 | 2.00 | 108 |
| 20260906_jd_bnpagems_g007_a_cvol_f62 | 62 | 37 | 2.00 | 74 |
| 20260906_jd_bnpagems_g007_a_cvol_f63 | 63 | 79 | 2.00 | 158 |
| 20260906_jd_bnpagems_g007_a_cvol_f64 | 64 | 19 | 2.00 | 38 |
| 20260906_jd_bnpagems_g007_a_mass_f01 | 1 | 4 | 5.50 | 22 |
| 20260906_jd_bnpagems_g007_a_mass_f02 | 2 | 133 | 0.89 | 119 |
| 20260906_jd_bnpagems_g007_a_mass_f03 | 3 | 51 | 2.33 | 119 |
| 20260906_jd_bnpagems_g007_a_mass_f04 | 4 | 31 | 3.84 | 119 |
| 20260906_jd_bnpagems_g007_a_mass_f05 | 5 | 86 | 1.38 | 119 |
| 20260906_jd_bnpagems_g007_a_mass_f06 | 6 | 56 | 2.13 | 119 |
| 20260906_jd_bnpagems_g007_a_mass_f07 | 7 | 33 | 3.61 | 119 |
| 20260906_jd_bnpagems_g007_a_mass_f08 | 8 | 42 | 2.83 | 119 |
| 20260906_jd_bnpagems_g007_a_mass_f09 | 9 | 84 | 1.42 | 119 |
| 20260906_jd_bnpagems_g007_a_mass_f10 | 10 | 35 | 3.40 | 119 |
| 20260906_jd_bnpagems_g007_a_mass_f11 | 11 | 63 | 1.89 | 119 |
| 20260906_jd_bnpagems_g007_a_mass_f12 | 12 | 63 | 1.89 | 119 |
| 20260906_jd_bnpagems_g007_a_mass_f13 | 13 | 42 | 2.83 | 119 |
| 20260906_jd_bnpagems_g007_a_mass_f14 | 14 | 38 | 3.13 | 119 |
| 20260906_jd_bnpagems_g007_a_mass_f15 | 15 | 27 | 4.41 | 119 |

| | | | | |
|---|---|---|---|---|
| 20260906_jd_bnpagems_g007_a_mass_f16 | 16 | 70 | 1.70 | 119 |
| 20260906_jd_bnpagems_g007_a_mass_f17 | 17 | 83 | 1.43 | 119 |
| 20260906_jd_bnpagems_g007_a_mass_f18 | 18 | 22 | 5.41 | 119 |
| 20260906_jd_bnpagems_g007_a_mass_f19 | 19 | 78 | 1.53 | 119 |
| 20260906_jd_bnpagems_g007_a_mass_f20 | 20 | 47 | 2.53 | 119 |
| 20260906_jd_bnpagems_g007_a_mass_f21 | 21 | 77 | 1.55 | 119 |
| 20260906_jd_bnpagems_g007_a_mass_f22 | 22 | 107 | 1.11 | 119 |
| 20260906_jd_bnpagems_g007_a_mass_f23 | 23 | 117 | 1.02 | 119 |
| 20260906_jd_bnpagems_g007_a_mass_f24 | 24 | 58 | 2.05 | 119 |
| 20260906_jd_bnpagems_g007_a_mass_f25 | 25 | 58 | 2.05 | 119 |
| 20260906_jd_bnpagems_g007_a_mass_f26 | 26 | 0 | 5.50 | 0 |
| 20260906_jd_bnpagems_g007_a_mass_f27 | 27 | 65 | 1.83 | 119 |
| 20260906_jd_bnpagems_g007_a_mass_f28 | 28 | 55 | 2.16 | 119 |
| 20260906_jd_bnpagems_g007_a_mass_f29 | 29 | 63 | 1.89 | 119 |
| 20260906_jd_bnpagems_g007_a_mass_f30 | 30 | 81 | 1.47 | 119 |
| 20260906_jd_bnpagems_g007_a_mass_f31 | 31 | 57 | 2.09 | 119 |
| 20260906_jd_bnpagems_g007_a_mass_f32 | 32 | 31 | 3.84 | 119 |
| 20260906_jd_bnpagems_g007_a_mass_f33 | 33 | 53 | 2.25 | 119 |
| 20260906_jd_bnpagems_g007_a_mass_f34 | 34 | 48 | 2.48 | 119 |
| 20260906_jd_bnpagems_g007_a_mass_f35 | 35 | 95 | 1.25 | 119 |
| 20260906_jd_bnpagems_g007_a_mass_f36 | 36 | 92 | 1.29 | 119 |
| 20260906_jd_bnpagems_g007_a_mass_f37 | 37 | 64 | 1.86 | 119 |
| 20260906_jd_bnpagems_g007_a_mass_f38 | 38 | 30 | 3.97 | 119 |
| 20260906_jd_bnpagems_g007_a_mass_f39 | 39 | 50 | 2.38 | 119 |
| 20260906_jd_bnpagems_g007_a_mass_f40 | 40 | 47 | 2.53 | 119 |
| 20260906_jd_bnpagems_g007_a_mass_f41 | 41 | 95 | 1.25 | 119 |
| 20260906_jd_bnpagems_g007_a_mass_f42 | 42 | 33 | 3.61 | 119 |

| | | | | |
|---|---|---|---|---|
| 20260906_jd_bnpagems_g007_a_mass_f43 | 43 | 70 | 1.70 | 119 |
| 20260906_jd_bnpagems_g007_a_mass_f44 | 44 | 69 | 1.72 | 119 |
| 20260906_jd_bnpagems_g007_a_mass_f45 | 45 | 38 | 3.13 | 119 |
| 20260906_jd_bnpagems_g007_a_mass_f46 | 46 | 53 | 2.25 | 119 |
| 20260906_jd_bnpagems_g007_a_mass_f47 | 47 | 0 | 5.50 | 0 |
| 20260906_jd_bnpagems_g007_a_mass_f48 | 48 | 39 | 3.05 | 119 |
| 20260906_jd_bnpagems_g007_a_mass_f49 | 49 | 56 | 2.13 | 119 |
| 20260906_jd_bnpagems_g007_a_mass_f50 | 50 | 65 | 1.83 | 119 |
| 20260906_jd_bnpagems_g007_a_mass_f51 | 51 | 70 | 1.70 | 119 |
| 20260906_jd_bnpagems_g007_a_mass_f52 | 52 | 124 | 0.96 | 119 |
| 20260906_jd_bnpagems_g007_a_mass_f53 | 53 | 53 | 2.25 | 119 |
| 20260906_jd_bnpagems_g007_a_mass_f54 | 54 | 65 | 1.83 | 119 |
| 20260906_jd_bnpagems_g007_a_mass_f55 | 55 | 57 | 2.09 | 119 |
| 20260906_jd_bnpagems_g007_a_mass_f56 | 56 | 127 | 0.94 | 119 |
| 20260906_jd_bnpagems_g007_a_mass_f57 | 57 | 78 | 1.53 | 119 |
| 20260906_jd_bnpagems_g007_a_mass_f58 | 58 | 39 | 3.05 | 119 |
| 20260906_jd_bnpagems_g007_a_mass_f59 | 59 | 80 | 1.49 | 119 |
| 20260906_jd_bnpagems_g007_a_mass_f60 | 60 | 72 | 1.65 | 119 |
| 20260906_jd_bnpagems_g007_a_mass_f61 | 61 | 54 | 2.20 | 119 |
| 20260906_jd_bnpagems_g007_a_mass_f62 | 62 | 37 | 3.22 | 119 |
| 20260906_jd_bnpagems_g007_a_mass_f63 | 63 | 79 | 1.51 | 119 |
| 20260906_jd_bnpagems_g007_a_mass_f64 | 64 | 19 | 5.50 | 104.5 |

| Name | Fraction Number | Peptide Concentration (ng/uL) | Volume Injected (uL) | Mass Injected (ng) |
|---|---|---|---|---|
| 20260831_jd_bnpagems_g007_b_cvol_f01 | 1 | 58 | 2.00 | 116 |
| 20260831_jd_bnpagems_g007_b_cvol_f02 | 2 | 65 | 2.00 | 130 |
| 20260831_jd_bnpagems_g007_b_cvol_f03 | 3 | 60 | 2.00 | 120 |

| | | | | |
|---|---|---|---|---|
| 20260831_jd_bnpagems_g007_b_cvol_f04 | 4 | 37 | 2.00 | 74 |
| 20260831_jd_bnpagems_g007_b_cvol_f05 | 5 | 60 | 2.00 | 120 |
| 20260831_jd_bnpagems_g007_b_cvol_f06 | 6 | 31 | 2.00 | 62 |
| 20260831_jd_bnpagems_g007_b_cvol_f07 | 7 | 47 | 2.00 | 94 |
| 20260831_jd_bnpagems_g007_b_cvol_f08 | 8 | 58 | 2.00 | 116 |
| 20260831_jd_bnpagems_g007_b_cvol_f09 | 9 | 43 | 2.00 | 86 |
| 20260831_jd_bnpagems_g007_b_cvol_f10 | 10 | 47 | 2.00 | 94 |
| 20260831_jd_bnpagems_g007_b_cvol_f11 | 11 | 55 | 2.00 | 110 |
| 20260831_jd_bnpagems_g007_b_cvol_f12 | 12 | 56 | 2.00 | 112 |
| 20260831_jd_bnpagems_g007_b_cvol_f13 | 13 | 56 | 2.00 | 112 |
| 20260831_jd_bnpagems_g007_b_cvol_f14 | 14 | 52 | 2.00 | 104 |
| 20260831_jd_bnpagems_g007_b_cvol_f15 | 15 | 58 | 2.00 | 116 |
| 20260831_jd_bnpagems_g007_b_cvol_f16 | 16 | 58 | 2.00 | 116 |
| 20260831_jd_bnpagems_g007_b_cvol_f17 | 17 | 54 | 2.00 | 108 |
| 20260831_jd_bnpagems_g007_b_cvol_f18 | 18 | 86 | 2.00 | 172 |
| 20260831_jd_bnpagems_g007_b_cvol_f19 | 19 | 48 | 2.00 | 96 |
| 20260831_jd_bnpagems_g007_b_cvol_f20 | 20 | 62 | 2.00 | 124 |
| 20260831_jd_bnpagems_g007_b_cvol_f21 | 21 | 94 | 2.00 | 188 |
| 20260831_jd_bnpagems_g007_b_cvol_f22 | 22 | 63 | 2.00 | 126 |
| 20260831_jd_bnpagems_g007_b_cvol_f23 | 23 | 72 | 2.00 | 144 |
| 20260831_jd_bnpagems_g007_b_cvol_f24 | 24 | 79 | 2.00 | 158 |
| 20260831_jd_bnpagems_g007_b_cvol_f25 | 25 | 86 | 2.00 | 172 |
| 20260831_jd_bnpagems_g007_b_cvol_f26 | 26 | 72 | 2.00 | 144 |
| 20260831_jd_bnpagems_g007_b_cvol_f27 | 27 | 47 | 2.00 | 94 |
| 20260831_jd_bnpagems_g007_b_cvol_f28 | 28 | 88 | 2.00 | 176 |

| | | | | |
|---|---|---|---|---|
| 20260831_jd_bnpagems_g007_b_cvol_f29 | 29 | 40 | 2.00 | 80 |
| 20260831_jd_bnpagems_g007_b_cvol_f30 | 30 | 48 | 2.00 | 96 |
| 20260831_jd_bnpagems_g007_b_cvol_f31 | 31 | 49 | 2.00 | 98 |
| 20260831_jd_bnpagems_g007_b_cvol_f32 | 32 | 59 | 2.00 | 118 |
| 20260831_jd_bnpagems_g007_b_cvol_f33 | 33 | 54 | 2.00 | 108 |
| 20260831_jd_bnpagems_g007_b_cvol_f34 | 34 | 75 | 2.00 | 150 |
| 20260831_jd_bnpagems_g007_b_cvol_f35 | 35 | 85 | 2.00 | 170 |
| 20260831_jd_bnpagems_g007_b_cvol_f36 | 36 | 154 | 2.00 | 308 |
| 20260831_jd_bnpagems_g007_b_cvol_f37 | 37 | 45 | 2.00 | 90 |
| 20260831_jd_bnpagems_g007_b_cvol_f38 | 38 | 75 | 2.00 | 150 |
| 20260831_jd_bnpagems_g007_b_cvol_f39 | 39 | 77 | 2.00 | 154 |
| 20260831_jd_bnpagems_g007_b_cvol_f40 | 40 | 71 | 2.00 | 142 |
| 20260831_jd_bnpagems_g007_b_cvol_f41 | 41 | 77 | 2.00 | 154 |
| 20260831_jd_bnpagems_g007_b_cvol_f42 | 42 | 77 | 2.00 | 154 |
| 20260831_jd_bnpagems_g007_b_cvol_f43 | 43 | 80 | 2.00 | 160 |
| 20260831_jd_bnpagems_g007_b_cvol_f44 | 44 | 105 | 2.00 | 210 |
| 20260831_jd_bnpagems_g007_b_cvol_f45 | 45 | 104 | 2.00 | 208 |
| 20260831_jd_bnpagems_g007_b_cvol_f46 | 46 | 144 | 2.00 | 288 |
| 20260831_jd_bnpagems_g007_b_cvol_f47 | 47 | 111 | 2.00 | 222 |
| 20260831_jd_bnpagems_g007_b_cvol_f48 | 48 | 95 | 2.00 | 190 |
| 20260831_jd_bnpagems_g007_b_cvol_f49 | 49 | 87 | 2.00 | 174 |
| 20260831_jd_bnpagems_g007_b_cvol_f50 | 50 | 52 | 2.00 | 104 |
| 20260831_jd_bnpagems_g007_b_cvol_f51 | 51 | 71 | 2.00 | 142 |
| 20260831_jd_bnpagems_g007_b_cvol_f52 | 52 | 132 | 2.00 | 264 |
| 20260831_jd_bnpagems_g007_b_cvol_f53 | 53 | 114 | 2.00 | 228 |

| | | | | |
|---|---|---|---|---|
| 20260831_jd_bnpagems_g007_b_cvol_f54 | 54 | 72 | 2.00 | 144 |
| 20260831_jd_bnpagems_g007_b_cvol_f55 | 55 | 60 | 2.00 | 120 |
| 20260831_jd_bnpagems_g007_b_cvol_f56 | 56 | 53 | 2.00 | 106 |
| 20260831_jd_bnpagems_g007_b_cvol_f57 | 57 | 67 | 2.00 | 134 |
| 20260831_jd_bnpagems_g007_b_cvol_f58 | 58 | 92 | 2.00 | 184 |
| 20260831_jd_bnpagems_g007_b_cvol_f59 | 59 | 41 | 2.00 | 82 |
| 20260831_jd_bnpagems_g007_b_cvol_f60 | 60 | 65 | 2.00 | 130 |
| 20260831_jd_bnpagems_g007_b_cvol_f61 | 61 | 48 | 2.00 | 96 |
| 20260831_jd_bnpagems_g007_b_cvol_f62 | 62 | 109 | 2.00 | 218 |
| 20260831_jd_bnpagems_g007_b_cvol_f63 | 63 | 85 | 2.00 | 170 |
| 20260831_jd_bnpagems_g007_b_cvol_f64 | 64 | 88 | 2.00 | 176 |
| 20260831_jd_bnpagems_g007_b_cmass_f01 | 1 | 58 | 2.45 | 142.28 |
| 20260831_jd_bnpagems_g007_b_cmass_f02 | 2 | 65 | 2.19 | 142.28 |
| 20260831_jd_bnpagems_g007_b_cmass_f03 | 3 | 60 | 2.37 | 142.28 |
| 20260831_jd_bnpagems_g007_b_cmass_f04 | 4 | 37 | 3.85 | 142.28 |
| 20260831_jd_bnpagems_g007_b_cmass_f05 | 5 | 60 | 2.37 | 142.28 |
| 20260831_jd_bnpagems_g007_b_cmass_f06 | 6 | 31 | 4.59 | 142.28 |
| 20260831_jd_bnpagems_g007_b_cmass_f07 | 7 | 47 | 3.03 | 142.28 |
| 20260831_jd_bnpagems_g007_b_cmass_f08 | 8 | 58 | 2.45 | 142.28 |
| 20260831_jd_bnpagems_g007_b_cmass_f09 | 9 | 43 | 3.31 | 142.28 |
| 20260831_jd_bnpagems_g007_b_cmass_f10 | 10 | 47 | 3.03 | 142.28 |
| 20260831_jd_bnpagems_g007_b_cmass_f11 | 11 | 55 | 2.59 | 142.28 |
| 20260831_jd_bnpagems_g007_b_cmass_f12 | 12 | 56 | 2.54 | 142.28 |
| 20260831_jd_bnpagems_g007_b_cmass_f13 | 13 | 56 | 2.54 | 142.28 |
| 20260831_jd_bnpagems_g007_b_cmass_f14 | 14 | 52 | 2.74 | 142.28 |

| | | | | |
|---|---|---|---|---|
| 20260831_jd_bnpagems_g007_b_cmass_f15 | 15 | 58 | 2.45 | 142.28 |
| 20260831_jd_bnpagems_g007_b_cmass_f16 | 16 | 58 | 2.45 | 142.28 |
| 20260831_jd_bnpagems_g007_b_cmass_f17 | 17 | 54 | 2.63 | 142.28 |
| 20260831_jd_bnpagems_g007_b_cmass_f18 | 18 | 86 | 1.65 | 142.28 |
| 20260831_jd_bnpagems_g007_b_cmass_f19 | 19 | 48 | 2.96 | 142.28 |
| 20260831_jd_bnpagems_g007_b_cmass_f20 | 20 | 62 | 2.29 | 142.28 |
| 20260831_jd_bnpagems_g007_b_cmass_f21 | 21 | 94 | 1.51 | 142.28 |
| 20260831_jd_bnpagems_g007_b_cmass_f22 | 22 | 63 | 2.26 | 142.28 |
| 20260831_jd_bnpagems_g007_b_cmass_f23 | 23 | 72 | 1.98 | 142.28 |
| 20260831_jd_bnpagems_g007_b_cmass_f24 | 24 | 79 | 1.80 | 142.28 |
| 20260831_jd_bnpagems_g007_b_cmass_f25 | 25 | 86 | 1.65 | 142.28 |
| 20260831_jd_bnpagems_g007_b_cmass_f26 | 26 | 72 | 1.98 | 142.28 |
| 20260831_jd_bnpagems_g007_b_cmass_f27 | 27 | 47 | 3.03 | 142.28 |
| 20260831_jd_bnpagems_g007_b_cmass_f28 | 28 | 88 | 1.62 | 142.28 |
| 20260831_jd_bnpagems_g007_b_cmass_f29 | 29 | 40 | 3.56 | 142.28 |
| 20260831_jd_bnpagems_g007_b_cmass_f30 | 30 | 48 | 2.96 | 142.28 |
| 20260831_jd_bnpagems_g007_b_cmass_f31 | 31 | 49 | 2.90 | 142.28 |
| 20260831_jd_bnpagems_g007_b_cmass_f32 | 32 | 59 | 2.41 | 142.28 |
| 20260831_jd_bnpagems_g007_b_cmass_f33 | 33 | 54 | 2.63 | 142.28 |
| 20260831_jd_bnpagems_g007_b_cmass_f34 | 34 | 75 | 1.90 | 142.28 |
| 20260831_jd_bnpagems_g007_b_cmass_f35 | 35 | 85 | 1.67 | 142.28 |
| 20260831_jd_bnpagems_g007_b_cmass_f36 | 36 | 154 | 0.92 | 142.28 |
| 20260831_jd_bnpagems_g007_b_cmass_f37 | 37 | 45 | 3.16 | 142.28 |
| 20260831_jd_bnpagems_g007_b_cmass_f38 | 38 | 75 | 1.90 | 142.28 |
| 20260831_jd_bnpagems_g007_b_cmass_f39 | 39 | 77 | 1.85 | 142.28 |

| | | | | |
|---|---|---|---|---|
| 20260831_jd_bnpagems_g007_b_cmass_f40 | 40 | 71 | 2.00 | 142.28 |
| 20260831_jd_bnpagems_g007_b_cmass_f41 | 41 | 77 | 1.85 | 142.28 |
| 20260831_jd_bnpagems_g007_b_cmass_f42 | 42 | 77 | 1.85 | 142.28 |
| 20260831_jd_bnpagems_g007_b_cmass_f43 | 43 | 80 | 1.78 | 142.28 |
| 20260831_jd_bnpagems_g007_b_cmass_f44 | 44 | 105 | 1.36 | 142.28 |
| 20260831_jd_bnpagems_g007_b_cmass_f45 | 45 | 104 | 1.37 | 142.28 |
| 20260831_jd_bnpagems_g007_b_cmass_f46 | 46 | 144 | 0.99 | 142.28 |
| 20260831_jd_bnpagems_g007_b_cmass_f47 | 47 | 111 | 1.28 | 142.28 |
| 20260831_jd_bnpagems_g007_b_cmass_f48 | 48 | 95 | 1.50 | 142.28 |
| 20260831_jd_bnpagems_g007_b_cmass_f49 | 49 | 87 | 1.64 | 142.28 |
| 20260831_jd_bnpagems_g007_b_cmass_f50 | 50 | 52 | 2.74 | 142.28 |
| 20260831_jd_bnpagems_g007_b_cmass_f51 | 51 | 71 | 2.00 | 142.28 |
| 20260831_jd_bnpagems_g007_b_cmass_f52 | 52 | 132 | 1.08 | 142.28 |
| 20260831_jd_bnpagems_g007_b_cmass_f53 | 53 | 114 | 1.25 | 142.28 |
| 20260831_jd_bnpagems_g007_b_cmass_f54 | 54 | 72 | 1.98 | 142.28 |
| 20260831_jd_bnpagems_g007_b_cmass_f55 | 55 | 60 | 2.37 | 142.28 |
| 20260831_jd_bnpagems_g007_b_cmass_f56 | 56 | 53 | 2.68 | 142.28 |
| 20260831_jd_bnpagems_g007_b_cmass_f57 | 57 | 67 | 2.12 | 142.28 |
| 20260831_jd_bnpagems_g007_b_cmass_f58 | 58 | 92 | 1.55 | 142.28 |
| 20260831_jd_bnpagems_g007_b_cmass_f59 | 59 | 41 | 3.47 | 142.28 |
| 20260831_jd_bnpagems_g007_b_cmass_f60 | 60 | 65 | 2.19 | 142.28 |
| 20260831_jd_bnpagems_g007_b_cmass_f61 | 61 | 48 | 2.96 | 142.28 |
| 20260831_jd_bnpagems_g007_b_cmass_f62 | 62 | 109 | 1.31 | 142.28 |
| 20260831_jd_bnpagems_g007_b_cmass_f63 | 63 | 85 | 1.67 | 142.28 |
| 20260831_jd_bnpagems_g007_b_cmass_f64 | 64 | 88 | 1.62 | 142.28 |

| Name | Fraction Number | Peptide Concentration (ng/uL) | Volume Injected (uL) | Mass Injected (ng) |
|---|---|---|---|---|
| 20260914_jd_bnpagems_g007_c_cvol_f01 | 1 | 23 | 2.00 | 46 |
| 20260914_jd_bnpagems_g007_c_cvol_f02 | 2 | 30 | 2.00 | 60 |
| 20260914_jd_bnpagems_g007_c_cvol_f03 | 3 | 41 | 2.00 | 82 |
| 20260914_jd_bnpagems_g007_c_cvol_f04 | 4 | 57 | 2.00 | 114 |
| 20260914_jd_bnpagems_g007_c_cvol_f05 | 5 | 44 | 2.00 | 88 |
| 20260914_jd_bnpagems_g007_c_cvol_f06 | 6 | 69 | 2.00 | 138 |
| 20260914_jd_bnpagems_g007_c_cvol_f07 | 7 | 42 | 2.00 | 84 |
| 20260914_jd_bnpagems_g007_c_cvol_f08 | 8 | 27 | 2.00 | 54 |
| 20260914_jd_bnpagems_g007_c_cvol_f09 | 9 | 28 | 2.00 | 56 |
| 20260914_jd_bnpagems_g007_c_cvol_f10 | 10 | 49 | 2.00 | 98 |
| 20260914_jd_bnpagems_g007_c_cvol_f11 | 11 | 34 | 2.00 | 68 |
| 20260914_jd_bnpagems_g007_c_cvol_f12 | 12 | 27 | 2.00 | 54 |
| 20260914_jd_bnpagems_g007_c_cvol_f13 | 13 | 45 | 2.00 | 90 |
| 20260914_jd_bnpagems_g007_c_cvol_f14 | 14 | 46 | 2.00 | 92 |
| 20260914_jd_bnpagems_g007_c_cvol_f15 | 15 | 27 | 2.00 | 54 |
| 20260914_jd_bnpagems_g007_c_cvol_f16 | 16 | 53 | 2.00 | 106 |
| 20260914_jd_bnpagems_g007_c_cvol_f17 | 17 | 45 | 2.00 | 90 |
| 20260914_jd_bnpagems_g007_c_cvol_f18 | 18 | 44 | 2.00 | 88 |
| 20260914_jd_bnpagems_g007_c_cvol_f19 | 19 | 64 | 2.00 | 128 |
| 20260914_jd_bnpagems_g007_c_cvol_f20 | 20 | 67 | 2.00 | 134 |
| 20260914_jd_bnpagems_g007_c_cvol_f21 | 21 | 68 | 2.00 | 136 |
| 20260914_jd_bnpagems_g007_c_cvol_f22 | 22 | 60 | 2.00 | 120 |
| 20260914_jd_bnpagems_g007_c_cvol_f23 | 23 | 67 | 2.00 | 134 |
| 20260914_jd_bnpagems_g007_c_cvol_f24 | 24 | 77 | 2.00 | 154 |

| | | | | |
|---|---|---|---|---|
| 20260914_jd_bnpagems_g007_c_cvol_f25 | 25 | 68 | 2.00 | 136 |
| 20260914_jd_bnpagems_g007_c_cvol_f26 | 26 | 30 | 2.00 | 60 |
| 20260914_jd_bnpagems_g007_c_cvol_f27 | 27 | 60 | 2.00 | 120 |
| 20260914_jd_bnpagems_g007_c_cvol_f28 | 28 | 83 | 2.00 | 166 |
| 20260914_jd_bnpagems_g007_c_cvol_f29 | 29 | 50 | 2.00 | 100 |
| 20260914_jd_bnpagems_g007_c_cvol_f30 | 30 | 34 | 2.00 | 68 |
| 20260914_jd_bnpagems_g007_c_cvol_f31 | 31 | 38 | 2.00 | 76 |
| 20260914_jd_bnpagems_g007_c_cvol_f32 | 32 | 78 | 2.00 | 156 |
| 20260914_jd_bnpagems_g007_c_cvol_f33 | 33 | 30 | 2.00 | 60 |
| 20260914_jd_bnpagems_g007_c_cvol_f34 | 34 | 120 | 2.00 | 240 |
| 20260914_jd_bnpagems_g007_c_cvol_f35 | 35 | 45 | 2.00 | 90 |
| 20260914_jd_bnpagems_g007_c_cvol_f36 | 36 | 92 | 2.00 | 184 |
| 20260914_jd_bnpagems_g007_c_cvol_f37 | 37 | 43 | 2.00 | 86 |
| 20260914_jd_bnpagems_g007_c_cvol_f38 | 38 | 33 | 2.00 | 66 |
| 20260914_jd_bnpagems_g007_c_cvol_f39 | 39 | 39 | 2.00 | 78 |
| 20260914_jd_bnpagems_g007_c_cvol_f40 | 40 | 45 | 2.00 | 90 |
| 20260914_jd_bnpagems_g007_c_cvol_f41 | 41 | 87 | 2.00 | 174 |
| 20260914_jd_bnpagems_g007_c_cvol_f42 | 42 | 46 | 2.00 | 92 |
| 20260914_jd_bnpagems_g007_c_cvol_f43 | 43 | 53 | 2.00 | 106 |
| 20260914_jd_bnpagems_g007_c_cvol_f44 | 44 | 50 | 2.00 | 100 |
| 20260914_jd_bnpagems_g007_c_cvol_f45 | 45 | 55 | 2.00 | 110 |
| 20260914_jd_bnpagems_g007_c_cvol_f46 | 46 | 121 | 2.00 | 242 |
| 20260914_jd_bnpagems_g007_c_cvol_f47 | 47 | 37 | 2.00 | 74 |
| 20260914_jd_bnpagems_g007_c_cvol_f48 | 48 | 82 | 2.00 | 164 |
| 20260914_jd_bnpagems_g007_c_cvol_f49 | 49 | 57 | 2.00 | 114 |

| | | | | |
|---|---|---|---|---|
| 20260914_jd_bnpagems_g007_c_cvol_f50 | 50 | 25 | 2.00 | 50 |
| 20260914_jd_bnpagems_g007_c_cvol_f51 | 51 | 114 | 2.00 | 228 |
| 20260914_jd_bnpagems_g007_c_cvol_f52 | 52 | 128 | 2.00 | 256 |
| 20260914_jd_bnpagems_g007_c_cvol_f53 | 53 | 73 | 2.00 | 146 |
| 20260914_jd_bnpagems_g007_c_cvol_f54 | 54 | 68 | 2.00 | 136 |
| 20260914_jd_bnpagems_g007_c_cvol_f55 | 55 | 49 | 2.00 | 98 |
| 20260914_jd_bnpagems_g007_c_cvol_f56 | 56 | 34 | 2.00 | 68 |
| 20260914_jd_bnpagems_g007_c_cvol_f57 | 57 | 68 | 2.00 | 136 |
| 20260914_jd_bnpagems_g007_c_cvol_f58 | 58 | 72 | 2.00 | 144 |
| 20260914_jd_bnpagems_g007_c_cvol_f59 | 59 | 40 | 2.00 | 80 |
| 20260914_jd_bnpagems_g007_c_cvol_f60 | 60 | 60 | 2.00 | 120 |
| 20260914_jd_bnpagems_g007_c_cvol_f61 | 61 | 28 | 2.00 | 56 |
| 20260914_jd_bnpagems_g007_c_cvol_f62 | 62 | 36 | 2.00 | 72 |
| 20260914_jd_bnpagems_g007_c_cvol_f63 | 63 | 54 | 2.00 | 108 |
| 20260914_jd_bnpagems_g007_c_cvol_f64 | 64 | 44 | 2.00 | 88 |
| 20260914_jd_bnpagems_g007_c_cmass_f01 | 1 | 23 | 4.76 | 109.47 |
| 20260914_jd_bnpagems_g007_c_cmass_f02 | 2 | 30 | 3.65 | 109.47 |
| 20260914_jd_bnpagems_g007_c_cmass_f03 | 3 | 41 | 2.67 | 109.47 |
| 20260914_jd_bnpagems_g007_c_cmass_f04 | 4 | 57 | 1.92 | 109.47 |
| 20260914_jd_bnpagems_g007_c_cmass_f05 | 5 | 44 | 2.49 | 109.47 |
| 20260914_jd_bnpagems_g007_c_cmass_f06 | 6 | 69 | 1.59 | 109.47 |
| 20260914_jd_bnpagems_g007_c_cmass_f07 | 7 | 42 | 2.61 | 109.47 |
| 20260914_jd_bnpagems_g007_c_cmass_f08 | 8 | 27 | 4.05 | 109.47 |
| 20260914_jd_bnpagems_g007_c_cmass_f09 | 9 | 28 | 3.91 | 109.47 |
| 20260914_jd_bnpagems_g007_c_cmass_f10 | 10 | 49 | 2.23 | 109.47 |

| | | | | |
|---|---|---|---|---|
| 20260914_jd_bnpagems_g007_c_cmass_f11 | 11 | 34 | 3.22 | 109.47 |
| 20260914_jd_bnpagems_g007_c_cmass_f12 | 12 | 27 | 4.05 | 109.47 |
| 20260914_jd_bnpagems_g007_c_cmass_f13 | 13 | 45 | 2.43 | 109.47 |
| 20260914_jd_bnpagems_g007_c_cmass_f14 | 14 | 46 | 2.38 | 109.47 |
| 20260914_jd_bnpagems_g007_c_cmass_f15 | 15 | 27 | 4.05 | 109.47 |
| 20260914_jd_bnpagems_g007_c_cmass_f16 | 16 | 53 | 2.07 | 109.47 |
| 20260914_jd_bnpagems_g007_c_cmass_f17 | 17 | 45 | 2.43 | 109.47 |
| 20260914_jd_bnpagems_g007_c_cmass_f18 | 18 | 44 | 2.49 | 109.47 |
| 20260914_jd_bnpagems_g007_c_cmass_f19 | 19 | 64 | 1.71 | 109.47 |
| 20260914_jd_bnpagems_g007_c_cmass_f20 | 20 | 67 | 1.63 | 109.47 |
| 20260914_jd_bnpagems_g007_c_cmass_f21 | 21 | 68 | 1.61 | 109.47 |
| 20260914_jd_bnpagems_g007_c_cmass_f22 | 22 | 60 | 1.82 | 109.47 |
| 20260914_jd_bnpagems_g007_c_cmass_f23 | 23 | 67 | 1.63 | 109.47 |
| 20260914_jd_bnpagems_g007_c_cmass_f24 | 24 | 77 | 1.42 | 109.47 |
| 20260914_jd_bnpagems_g007_c_cmass_f25 | 25 | 68 | 1.61 | 109.47 |
| 20260914_jd_bnpagems_g007_c_cmass_f26 | 26 | 30 | 3.65 | 109.47 |
| 20260914_jd_bnpagems_g007_c_cmass_f27 | 27 | 60 | 1.82 | 109.47 |
| 20260914_jd_bnpagems_g007_c_cmass_f28 | 28 | 83 | 1.32 | 109.47 |
| 20260914_jd_bnpagems_g007_c_cmass_f29 | 29 | 50 | 2.19 | 109.47 |
| 20260914_jd_bnpagems_g007_c_cmass_f30 | 30 | 34 | 3.22 | 109.47 |
| 20260914_jd_bnpagems_g007_c_cmass_f31 | 31 | 38 | 2.88 | 109.47 |
| 20260914_jd_bnpagems_g007_c_cmass_f32 | 32 | 78 | 1.40 | 109.47 |
| 20260914_jd_bnpagems_g007_c_cmass_f33 | 33 | 30 | 3.65 | 109.47 |
| 20260914_jd_bnpagems_g007_c_cmass_f34 | 34 | 120 | 0.91 | 109.47 |
| 20260914_jd_bnpagems_g007_c_cmass_f35 | 35 | 45 | 2.43 | 109.47 |

| | | | | |
|---|---|---|---|---|
| 20260914_jd_bnpagems_g007_c_cmass_f36 | 36 | 92 | 1.19 | 109.47 |
| 20260914_jd_bnpagems_g007_c_cmass_f37 | 37 | 43 | 2.55 | 109.47 |
| 20260914_jd_bnpagems_g007_c_cmass_f38 | 38 | 33 | 3.32 | 109.47 |
| 20260914_jd_bnpagems_g007_c_cmass_f39 | 39 | 39 | 2.81 | 109.47 |
| 20260914_jd_bnpagems_g007_c_cmass_f40 | 40 | 45 | 2.43 | 109.47 |
| 20260914_jd_bnpagems_g007_c_cmass_f41 | 41 | 87 | 1.26 | 109.47 |
| 20260914_jd_bnpagems_g007_c_cmass_f42 | 42 | 46 | 2.38 | 109.47 |
| 20260914_jd_bnpagems_g007_c_cmass_f43 | 43 | 53 | 2.07 | 109.47 |
| 20260914_jd_bnpagems_g007_c_cmass_f44 | 44 | 50 | 2.19 | 109.47 |
| 20260914_jd_bnpagems_g007_c_cmass_f45 | 45 | 55 | 1.99 | 109.47 |
| 20260914_jd_bnpagems_g007_c_cmass_f46 | 46 | 121 | 0.90 | 109.47 |
| 20260914_jd_bnpagems_g007_c_cmass_f47 | 47 | 37 | 2.96 | 109.47 |
| 20260914_jd_bnpagems_g007_c_cmass_f48 | 48 | 82 | 1.33 | 109.47 |
| 20260914_jd_bnpagems_g007_c_cmass_f49 | 49 | 57 | 1.92 | 109.47 |
| 20260914_jd_bnpagems_g007_c_cmass_f50 | 50 | 25 | 4.38 | 109.47 |
| 20260914_jd_bnpagems_g007_c_cmass_f51 | 51 | 114 | 0.96 | 109.47 |
| 20260914_jd_bnpagems_g007_c_cmass_f52 | 52 | 128 | 0.86 | 109.47 |
| 20260914_jd_bnpagems_g007_c_cmass_f53 | 53 | 73 | 1.50 | 109.47 |
| 20260914_jd_bnpagems_g007_c_cmass_f54 | 54 | 68 | 1.61 | 109.47 |
| 20260914_jd_bnpagems_g007_c_cmass_f55 | 55 | 49 | 2.23 | 109.47 |
| 20260914_jd_bnpagems_g007_c_cmass_f56 | 56 | 34 | 3.22 | 109.47 |
| 20260914_jd_bnpagems_g007_c_cmass_f57 | 57 | 68 | 1.61 | 109.47 |
| 20260914_jd_bnpagems_g007_c_cmass_f58 | 58 | 72 | 1.52 | 109.47 |
| 20260914_jd_bnpagems_g007_c_cmass_f59 | 59 | 40 | 2.74 | 109.47 |
| 20260914_jd_bnpagems_g007_c_cmass_f60 | 60 | 60 | 1.82 | 109.47 |

| | | | | |
| --- | --- | --- | --- | --- |
| 20260914_jd_bnpagems_g007_c_cmass_f61 | 61 | 28 | 3.91 | 109.47 |
| 20260914_jd_bnpagems_g007_c_cmass_f62 | 62 | 36 | 3.04 | 109.47 |
| 20260914_jd_bnpagems_g007_c_cmass_f63 | 63 | 54 | 2.03 | 109.47 |
| 20260914_jd_bnpagems_g007_c_cmass_f64 | 64 | 44 | 2.49 | 109.47 |

| Name | Fraction Number | Peptide Concentration (ng/uL) | Volume Injected (uL) | Mass Injected (ng) |
| --- | --- | --- | --- | --- |
| 20260822_jd_bnpagems_g006_b_f01 | 1 | 1 | 8.00 | 8 |
| 20260822_jd_bnpagems_g006_b_f02 | 2 | 32 | 6.25 | 200 |
| 20260822_jd_bnpagems_g006_b_f03 | 3 | 33 | 6.06 | 200 |
| 20260822_jd_bnpagems_g006_b_f04 | 4 | 10 | 8.00 | 80 |
| 20260822_jd_bnpagems_g006_b_f05 | 5 | 125 | 1.60 | 200 |
| 20260822_jd_bnpagems_g006_b_f06 | 6 | 3 | 8.00 | 24 |
| 20260822_jd_bnpagems_g006_b_f07 | 7 | 26 | 7.69 | 200 |
| 20260822_jd_bnpagems_g006_b_f08 | 8 | 14 | 8.00 | 112 |
| 20260822_jd_bnpagems_g006_b_f09 | 9 | 82 | 2.44 | 200 |
| 20260822_jd_bnpagems_g006_b_f10 | 10 | 26 | 7.69 | 200 |
| 20260822_jd_bnpagems_g006_b_f11 | 11 | 35 | 5.71 | 200 |
| 20260822_jd_bnpagems_g006_b_f12 | 12 | 34 | 5.88 | 200 |
| 20260822_jd_bnpagems_g006_b_f13 | 13 | 41 | 4.88 | 200 |
| 20260822_jd_bnpagems_g006_b_f14 | 14 | 44 | 4.55 | 200 |
| 20260822_jd_bnpagems_g006_b_f15 | 15 | 23 | 8.00 | 184 |
| 20260822_jd_bnpagems_g006_b_f16 | 16 | 42 | 4.76 | 200 |
| 20260822_jd_bnpagems_g006_b_f17 | 17 | 25 | 8.00 | 200 |
| 20260822_jd_bnpagems_g006_b_f18 | 18 | 119 | 1.68 | 200 |
| 20260822_jd_bnpagems_g006_b_f19 | 19 | 0 | 8.00 | 0 |

| | | | | |
|---|---|---|---|---|
| 20260822_jd_bnpagems_g006_b_f20 | 20 | 50 | 4.00 | 200 |
| 20260822_jd_bnpagems_g006_b_f21 | 21 | 33 | 6.06 | 200 |
| 20260822_jd_bnpagems_g006_b_f22 | 22 | 207 | 0.97 | 200 |
| 20260822_jd_bnpagems_g006_b_f23 | 23 | 193 | 1.04 | 200 |
| 20260822_jd_bnpagems_g006_b_f24 | 24 | 80 | 2.50 | 200 |
| 20260822_jd_bnpagems_g006_b_f25 | 25 | 97 | 2.06 | 200 |
| 20260822_jd_bnpagems_g006_b_f26 | 26 | 30 | 6.67 | 200 |
| 20260822_jd_bnpagems_g006_b_f27 | 27 | 28 | 7.14 | 200 |
| 20260822_jd_bnpagems_g006_b_f28 | 28 | 125 | 1.60 | 200 |
| 20260822_jd_bnpagems_g006_b_f29 | 29 | 16 | 8.00 | 128 |
| 20260822_jd_bnpagems_g006_b_f30 | 30 | 56 | 3.57 | 200 |
| 20260822_jd_bnpagems_g006_b_f31 | 31 | 154 | 1.30 | 200 |
| 20260822_jd_bnpagems_g006_b_f32 | 32 | 63 | 3.17 | 200 |
| 20260822_jd_bnpagems_g006_b_f33 | 33 | 65 | 3.08 | 200 |
| 20260822_jd_bnpagems_g006_b_f34 | 34 | 9 | 8.00 | 72 |
| 20260822_jd_bnpagems_g006_b_f35 | 35 | 9 | 8.00 | 72 |
| 20260822_jd_bnpagems_g006_b_f36 | 36 | 48 | 4.17 | 200 |
| 20260822_jd_bnpagems_g006_b_f37 | 37 | 134 | 1.49 | 200 |
| 20260822_jd_bnpagems_g006_b_f38 | 38 | 49 | 4.08 | 200 |
| 20260822_jd_bnpagems_g006_b_f39 | 39 | 56 | 3.57 | 200 |
| 20260822_jd_bnpagems_g006_b_f40 | 40 | 45 | 4.44 | 200 |
| 20260822_jd_bnpagems_g006_b_f41 | 41 | 63 | 3.17 | 200 |
| 20260822_jd_bnpagems_g006_b_f42 | 42 | 72 | 2.78 | 200 |
| 20260822_jd_bnpagems_g006_b_f43 | 43 | 14 | 8.00 | 112 |
| 20260822_jd_bnpagems_g006_b_f44 | 44 | 43 | 4.65 | 200 |

| | | | | |
|---|---|---|---|---|
| 20260822_jd_bnpagems_g006_b_f45 | 45 | 87 | 2.30 | 200 |
| 20260822_jd_bnpagems_g006_b_f46 | 46 | 35 | 5.71 | 200 |
| 20260822_jd_bnpagems_g006_b_f47 | 47 | 18 | 8.00 | 144 |
| 20260822_jd_bnpagems_g006_b_f48 | 48 | 148 | 1.35 | 200 |
| 20260822_jd_bnpagems_g006_b_f49 | 49 | 34 | 5.88 | 200 |
| 20260822_jd_bnpagems_g006_b_f50 | 50 | 46 | 4.35 | 200 |
| 20260822_jd_bnpagems_g006_b_f51 | 51 | 323 | 0.62 | 200 |
| 20260822_jd_bnpagems_g006_b_f52 | 52 | 103 | 1.94 | 200 |
| 20260822_jd_bnpagems_g006_b_f53 | 53 | 30 | 6.67 | 200 |
| 20260822_jd_bnpagems_g006_b_f54 | 54 | 18 | 8.00 | 144 |
| 20260822_jd_bnpagems_g006_b_f55 | 55 | 35 | 5.71 | 200 |
| 20260822_jd_bnpagems_g006_b_f56 | 56 | 44 | 4.55 | 200 |
| 20260822_jd_bnpagems_g006_b_f57 | 57 | 24 | 8.00 | 192 |
| 20260822_jd_bnpagems_g006_b_f58 | 58 | 59 | 3.39 | 200 |
| 20260822_jd_bnpagems_g006_b_f59 | 59 | 58 | 3.45 | 200 |
| 20260822_jd_bnpagems_g006_b_f60 | 60 | 54 | 3.70 | 200 |
| 20260822_jd_bnpagems_g006_b_f61 | 61 | 125 | 1.60 | 200 |
| 20260822_jd_bnpagems_g006_b_f62 | 62 | 27 | 7.41 | 200 |
| 20260822_jd_bnpagems_g006_b_f63 | 63 | 30 | 6.67 | 200 |
| 20260822_jd_bnpagems_g006_b_f64 | 64 | 30 | 6.67 | 200 |

**Table S2.CORUM-identified complexes from the 200 ng target mass sample that were <$30^{th}$ abundance percentile, >75% subunit coverage, and had >3 subunits.**

| corum_id | complex_name | corum_organism | fraction_number | n_components_in_complex | n_components_coeluting | coverage | evidence_tier | median_peak_height | total_peak_height | abundance_percentile | abundance_class | redundant_with_other_corum_entry | coeluting_genes |
|---|---|---|---|---|---|---|---|---|---|---|---|---|---|
| 2970 | mTORC1 complex (MLST8, MTOR, RAPTOR) | Human | 4 | 3 | 3 | 1 | complete (100%) | 72.2 | 242.2 | 11 | low | TRUE | MLST8;MTOR;RPTOR |
| 7898 | NADPH oxidase, cytosolic subcomplex | Human | 6 | 3 | 3 | 1 | complete (100%) | 74.2 | 210.9 | 11.5 | low | FALSE | NCF1;NCF2;NCF4 |
| 1041 | Alpha-dystrobrevin-ZO-1-actin complex | Human | 8 | 3 | 3 | 1 | complete (100%) | 75.2 | 4250.2 | 11.8 | low | FALSE | ACTB;DTNA;TJP1 |
| 1041 | Alpha-dystrobrevin-ZO-1-actin complex | Human | 2 | 3 | 3 | 1 | complete (100%) | 103.3 | 4445.2 | 18.5 | low | FALSE | ACTB;DTNA;TJP1 |
| 7477 | MIA2-MIA3-PREB complex | Human | 2 | 3 | 3 | 1 | complete (100%) | 111.7 | 523 | 20.4 | low | TRUE | MIA2;MIA3;PREB |

| | | | | | | | | | | | | | |
|---|---|---|---|---|---|---|---|---|---|---|---|---|---|
| 7478 | MIA2-MIA3-PREB complex | Human | 2 | 3 | 3 | 1 | complete (100%) | 111.7 | 523 | 20.4 | low | TRUE | MIA2;MIA3;PREB |
| 8169 | CD63-PDCD6IP-SDCBP complex | Human | 43 | 3 | 3 | 1 | complete (100%) | 112.4 | 1178.8 | 20.6 | low | FALSE | CD63;PDCD6IP;SDCBP |
| 11730 | AMPK (PRKAA1; PRKAB1; PRKAG1) | Human | 2 | 3 | 3 | 1 | complete (100%) | 115.1 | 436.4 | 21.3 | low | FALSE | PRKAA1;PRKAB1;PRKAG1 |
| 11732 | AMPK (PRKAA2; PRKAB1; PRKAG1) | Human | 2 | 3 | 3 | 1 | complete (100%) | 115.1 | 950.6 | 21.3 | low | FALSE | PRKAA2;PRKAB1;PRKAG1 |
| 5222 | LAMTOR2-LAMTOR3-MAP2K1 complex | Human | 2 | 3 | 3 | 1 | complete (100%) | 118.3 | 823.8 | 21.9 | low | FALSE | LAMTOR2;LAMTOR3;MAP2K1 |
| 8306 | Ragulator complex | Human | 2 | 3 | 3 | 1 | complete (100%) | 118.3 | 585.5 | 21.9 | low | FALSE | LAMTOR1;LAMTOR2;LAMTOR3 |

| | | | | | | | | | | | | | |
|---|---|---|---|---|---|---|---|---|---|---|---|---|---|
| 11730 | AMPK (PRKAA1; PRKAB1; PRKAG1) | Human | 4 | 3 | 3 | 1 | complete (100%) | 120.6 | 326.8 | 22.3 | low | FALSE | PRKAA1;PRKAB1;PRKAG1 |
| 11732 | AMPK (PRKAA2; PRKAB1; PRKAG1) | Human | 4 | 3 | 3 | 1 | complete (100%) | 120.6 | 775.9 | 22.3 | low | FALSE | PRKAA2;PRKAB1;PRKAG1 |
| 7477 | MIA2-MIA3-PREB complex | Human | 4 | 3 | 3 | 1 | complete (100%) | 122.6 | 608.2 | 22.8 | low | TRUE | MIA2;MIA3;PREB |
| 7478 | MIA2-MIA3-PREB complex | Human | 4 | 3 | 3 | 1 | complete (100%) | 122.6 | 608.2 | 22.8 | low | TRUE | MIA2;MIA3;PREB |
| 2720 | Casein kinase II (beta-dimer, alpha, alpha') | Human | 36 | 3 | 3 | 1 | complete (100%) | 123.9 | 999.5 | 23 | low | TRUE | CSNK2A1;CSNK2A2;CSNK2B |
| 2734 | APH1A-PSEN1-NCSTN complex | Human | 36 | 3 | 3 | 1 | complete (100%) | 124.2 | 2104.3 | 23.1 | low | TRUE | APH1A;NCSTN;PSEN1 |
| 6263 | MPP7-DLG1-LIN7C complex | Human | 21 | 3 | 3 | 1 | compl | 130.4 | 310.5 | 24.4 | low | FALSE | DLG1;LIN7C;MPP7 |

| | | | | | | | | | | | | | |
|---|---|---|---|---|---|---|---|---|---|---|---|---|---|
| | | | | | | | ete (100%) | | | | | | |
| 11730 | AMPK (PRKAA1; PRKAB1; PRKAG1) | Human | 28 | 3 | 3 | 1 | complete (100%) | 131.7 | 443.8 | 24.7 | low | FALSE | PRKAA1;PRKAB1;PRKAG1 |
| 7166 | Heterotrimeric G protein complex (GNAS-L, GNB2, GNG5) | Human | 25 | 3 | 3 | 1 | complete (100%) | 137.1 | 518.1 | 25.8 | medium | FALSE | GNAS;GNB2;GNG5 |
| 7205 | Heterotrimeric G protein complex (GNAS-L, GNB2, GNG12) | Human | 25 | 3 | 3 | 1 | complete (100%) | 137.1 | 484.1 | 25.8 | medium | FALSE | GNAS;GNB2;GNG12 |
| 7477 | MIA2-MIA3-PREB complex | Human | 8 | 3 | 3 | 1 | complete (100%) | 137.9 | 650.8 | 26 | medium | TRUE | MIA2;MIA3;PREB |
| 7478 | MIA2-MIA3-PREB complex | Human | 8 | 3 | 3 | 1 | complete (100%) | 137.9 | 650.8 | 26 | medium | TRUE | MIA2;MIA3;PREB |
| 7881 | NMD3-RAN-XPO1 complex | Human | 36 | 3 | 3 | 1 | complete (10 | 147.9 | 779.5 | 27.9 | medium | FALSE | NMD3;RAN;XPO1 |

| | | | | | | | | | | | | | |
|---|---|---|---|---|---|---|---|---|---|---|---|---|---|
| | | | | | | | 0%) | | | | | | |
| 7085 | Heterotrimeric G protein complex (GNAI1, GNB5, GNG11) | Human | 43 | 3 | 3 | 1 | complete (100%) | 149.1 | 1248.1 | 28.1 | medium | FALSE | GNAI1;GNB5;GNG11 |
| 7203 | Heterotrimeric G protein complex (GNAS-L, GNB5, GNG11) | Human | 43 | 3 | 3 | 1 | complete (100%) | 149.1 | 6355.1 | 28.1 | medium | FALSE | GNAS;GNB5;GNG11 |
| 6263 | MPP7-DLG1-LIN7C complex | Human | 42 | 3 | 3 | 1 | complete (100%) | 152 | 475.1 | 28.6 | medium | FALSE | DLG1;LIN7C;MPP7 |
| 3129 | DHX9-SND1-STAT6 complex | Human | 36 | 3 | 3 | 1 | complete (100%) | 158.9 | 1337.3 | 29.8 | medium | FALSE | DHX9;SND1;STAT6 |
| 994 | GAA1-GPI8-PIGT-PIG-PIGS complex | Human | 4 | 5 | 4 | 0.8 | strong (>75%) | 51.7 | 229.3 | 6.2 | low | FALSE | GPAA1;PIGK;PIGS;PIGT |
| 994 | GAA1-GPI8-PIGT-PIG-PIGS complex | Human | 2 | 5 | 5 | 1 | complete (100%) | 71.5 | 309.4 | 10.8 | low | FALSE | GPAA1;PIGK;PIGS;PIGT;PIGU |

| | | | | | | | | | | | | | |
|---|---|---|---|---|---|---|---|---|---|---|---|---|---|
| 994 | GAA1-GPI8-PIGT-PIG-PIGS complex | Human | 8 | 5 | 4 | 0.8 | strong (>75%) | 80.4 | 335.9 | 13.1 | low | FALSE | GPAA1;PIGK;PIGS;PIGT |
| 11689 | mTORC1-RRAGB-RRAGD complex | Human | 4 | 5 | 4 | 0.8 | strong (>75%) | 97.5 | 365 | 17 | low | FALSE | MLST8;MTOR;RPTOR;RRAGD |
| 8307 | Ragulator-Rag complex | Human | 2 | 5 | 4 | 0.8 | strong (>75%) | 104.1 | 675.4 | 18.6 | low | FALSE | LAMTOR1;LAMTOR2;LAMTOR3;RRAGD |
| 8324 | Ragulator complex | Human | 2 | 5 | 5 | 1 | complete (100%) | 118.3 | 940.5 | 21.9 | low | FALSE | LAMTOR1;LAMTOR2;LAMTOR3;LAMTOR4;LAMTOR5 |
| 7911 | NADPH oxidase | Human | 6 | 6 | 5 | 0.83 | strong (>75%) | 116 | 1326.8 | 21.5 | low | FALSE | CYBB;NCF1;NCF2;NCF4;RAC1 |
| 8325 | Ragulator-Rag complex | Human | 2 | 7 | 6 | 0.86 | strong (>75%) | 122.5 | 1067.1 | 22.8 | low | FALSE | LAMTOR1;LAMTOR2;LAMTOR3;LAMTOR4;LAMTOR5;RRAGA |
| 1097 | eIF3 complex (EIF3S6, EIF3S5, EIF3S4, | Human | 8 | 13 | 10 | 0.77 | stron | 133.8 | 2432.9 | 25.1 | medium | FALSE | EIF3A;EIF3B;EIF3D;EIF3E;EIF3F;EI |

| | | | | | | | | | | | | | |
|---|---|---|---|---|---|---|---|---|---|---|---|---|---|
| | EIF3S3, EIF3S6IP, EIF3S2, EIF3S9, EIF3S12, EIF3S10, EIF3S8, EIF3S1, EIF3S7, PCID1) | | | | | | g (>75%) | | | | | | F3H;EIF3I;EIF3K;EIF3L;EIF3M |

**Table S3. Low-abundance complexes selected for further analysis, with expected and observed molecular weight and fraction of occurrence.**

| corum_id | complex_name | coeluting_genes | coverage | expected_mw_kDa | expected_fraction | observed_mw_kDa | observed_fraction |
| --- | --- | --- | --- | --- | --- | --- | --- |
| 11730 | AMPK (PRKAA1; PRKAB1; PRKAG1) | PRKAA1;PRKAB1;PRKAG1 | 1 | 132.00 | 40.72 | 141.72 | 40 |
| 2720 | Casein kinase II (beta-dimer, alpha, alpha') | CSNK2A1;CSNK2A2;CSNK2B | 1 | 136.10 | 40.41 | 209.73 | 36 |
| 2970 | mTORC1 complex (MLST8, MTOR, RAPTOR) | MLST8;MTOR;RPTOR | 1 | 473.80 | 27.68 | 4826.28 | 4 |
| 994 | GAA1-GPI8-PIGT-PIG-PIGS complex | PIGK;PIGS;PIGT;PIGU | 1 | 290.30 | 32.68 | 5871.30 | 2 |
| 1097 | eIF3 complex (EIF3S6, EIF3S5, EIF3S4, EIF3S3, EIF3S6IP, EIF3S2, EIF3S9, EIF3S12, EIF3S10, EIF3S8, EIF3S1, EIF3S7, PCID1) | EIF3A;EIF3B;EIF3D;EIF3E;EIF3F;EIF3H;EIF3I;EIF3K;EIF3L;EIF3M | 0.77 | 714.40 | 23.49 | 3261.14 | 8 |
| 6263 | MPP7-DLG1-LIN7C complex | DLG1;LIN7C;MPP7 | 1 | 187.80 | 37.13 | 116.49 | 42 |
| 7478 | MIA2-MIA3-PREB complex | MIA2;MIA3;PREB | 1 | 419.00 | 28.94 | 3261.14 | 8 |
| 7205 | Heterotrimeric G protein complex (GNAS-L, GNB2, GNG12) | GNAS;GNB2;GNG12 | 1 | 73.30 | 46.73 | 616.36 | 25 |
| 7166 | Heterotrimeric G protein complex (GNAS-L, GNB2, GNG5) | GNAS;GNB2;GNG5 | 1 | 72.60 | 46.82 | 616.36 | 25 |
